# Multidimensional behavioral profiles converge across structural and functional network patterns in patients with focal brain lesions

**DOI:** 10.64898/2026.12.29.777378

**Authors:** Yong Jiao, Nandi Zhang, Joseph Griffis, Joel Bruss, Carrie Brandauer, Amy Barry, Daniel Tranel, Aaron D. Boes, Mark Yu Zhang, Jing Jiang

## Abstract

Focal brain lesions are associated with diverse, co-occurring neuropsychiatric and behavioral problems, yet how their multidimensional behavioral profiles relate to distributed brain networks remains poorly understood. By mapping lesions onto normative connectomes, we related structural and functional disconnection to 23 measures across somatic/cognitive, internalizing, externalizing, and interpersonal domains in 160 patients. Regularized canonical correlation analysis identified two brain–behavior dimensions: Somato-Cognitive Compromise, distinguishing neurological and cognitive complaints from gastrointestinal complaints and emotional distress, and Social-Behavioral Dysregulation, contrasting interpersonal withdrawal and fear-related behavioral restriction with activation and aggression. Both were validated in 78 additional patients. Separate structural and functional network models identified similar behavioral profiles and moderately correlated network patterns, and a combined model largely preserved each modality’s pattern. Only the functional cortical pattern of Somato-Cognitive Compromise showed significant spatial correspondence with normative gene expression and norepinephrine transporter density. These findings advance a multidimensional, multimodal understanding of brain–behavior relationships beyond individual symptoms and syndromes.

---

Focal brain lesions have been associated with diverse neuropsychiatric manifestations, including depression^1^, anxiety^2^, aggression^3^, and acquired criminal behavior^4,5^. Although these manifestations are associated with damage to specific brain locations, the affected functions often depend on distributed brain networks^6^. Lesion network mapping has helped identify these networks by showing that lesions in different locations associated with similar clinical manifestations can be connected to common brain circuits^7–9^. These findings have advanced our understanding of how focal brain damage relates to complex human behavior. Yet previous lesion studies have largely focused on individual symptoms or clinical syndromes, whereas patients with focal brain lesions often experience problems across multiple aspects of behavior, including somatic and cognitive complaints, emotional distress, behavioral tendencies, and interpersonal difficulties^10^.

These problems can co-occur, and dimensional models of psychopathology have identified common patterns of symptoms, including internalizing and externalizing dimensions^11,12^. Studies in patients with focal brain lesions^10^ and traumatic brain injury^13^ have further identified patterns of co-occurring psychiatric symptoms, supporting the relevance of dimensional approaches in neurological populations. Lesion-based studies have also identified a transdiagnostic brain network associated with multiple psychiatric disorders^14^ and a lesion-derived emotion regulation network implicated in several neuropsychiatric conditions^15^. Multivariate lesion–symptom mapping has examined relationships between distributed lesion patterns and individual cognitive or motor outcomes^16^. Other studies have jointly analyzed multiple brain and behavioral measures, linking lesion anatomy to several memory measures^17^, structural and functional lesion-derived network features to selected sensorimotor outcomes^18^, and functional connectivity to multidomain neurological and cognitive deficits following stroke^19^. Despite these advances, previous studies have primarily focused on specific psychiatric or neurological conditions or selected cognitive and behavioral outcomes. How lesion-derived networks relate to broader behavioral profiles remains poorly understood. Jointly examining multiple behavioral measures can reveal associations that extend across conventional clinical domains and are not directly captured by analyses of individual outcomes, providing a more comprehensive understanding of brain–behavior relationships.

A further question is whether structural and functional lesion-derived networks relate to the same behavioral profiles or capture different aspects of behavioral variation. Structural disconnection (SDC) characterizes the white matter pathways potentially disrupted by focal damage^20,21^, whereas functional disconnection (FDC) characterizes the distributed functional networks associated with lesion locations^7,22^. Although structural connectivity contributes to functional network organization^23^, previous lesion studies have shown that structural and functional disconnection can differ in their associations with behavioral outcomes^18,22^. Whether these differences extend to multidimensional behavioral profiles remains unclear. Because both measures derive from lesion location, a related question is what information they capture beyond location itself. In a recent stroke analysis, structural lesion connectivity improved prediction of cognitive impairment beyond lesion location, whereas lesion location contributed negligibly when network measures were included^24^. This question remains to be examined for multidimensional behavioral profiles.

Beyond their associations with behavior, structural and functional disconnection patterns may also differ in their relationships with normative molecular architecture. Regional gene expression and neurotransmitter receptor and transporter distributions vary across the cortex and are related to large-scale brain organization^25,26^. Examining their spatial correspondence with structural and functional disconnection patterns may provide additional biological context for the identified brain–behavior relationships.

In this study, we examined how structural and functional disconnection relate to a broad range of behavioral problems in 160 patients with focal brain lesions. We assessed 23 Specific Problems scales from the Minnesota Multiphasic Personality Inventory-2-Restructured Form (MMPI-2-RF), covering somatic/cognitive, internalizing, externalizing, and interpersonal domains. We used regularized canonical correlation analysis (rCCA), a multivariate method that identifies combinations of brain features and behavioral measures whose scores are maximally correlated under regularization. This approach allowed us to identify behavioral profiles associated with distributed brain networks rather than defining dimensions from behavioral measures alone. We first applied rCCA to SDC and FDC features separately, then fitted a combined model to examine their joint representation within the same brain–behavior dimensions, and compared behavioral profiles and spatial patterns across the three models. To assess whether lesion location could account for these dimensions, we also fitted models using lesion location features alone and together with both network feature sets. We then examined the spatial correspondence of the identified brain patterns with normative gene expression and neurotransmitter receptor and transporter distributions (Fig. 1). Finally, we sought to validate the brain–behavior associations in 78 additional patients.

**Figure 1.**
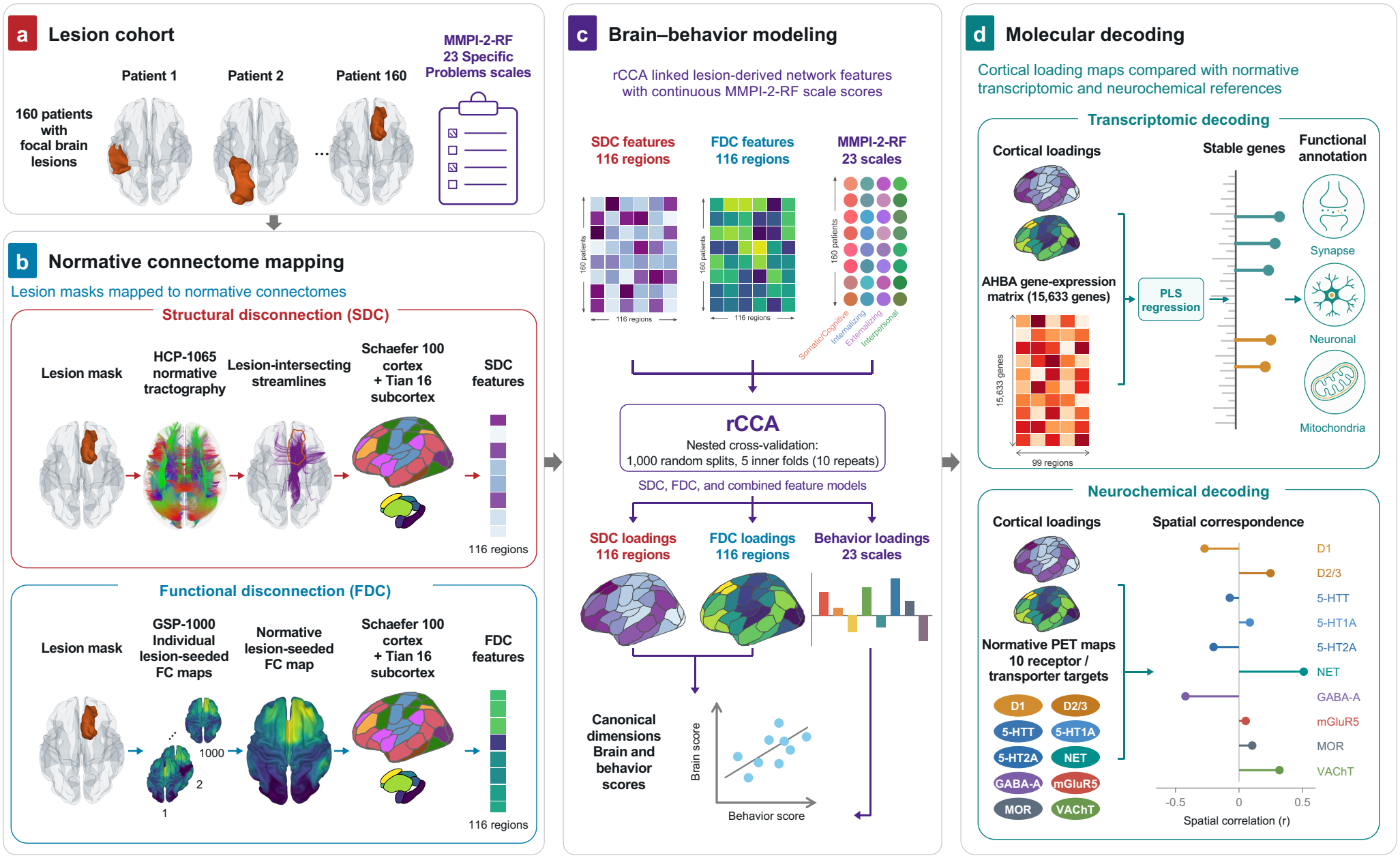
Framework for identifying multivariate dimensions linking focal lesion-derived network features and multidimensional Minnesota Multiphasic Personality Inventory-2-Restructured Form (MMPI-2-RF) profiles. **a**, Cohort of 160 patients with focal brain lesions assessed with the 23 MMPI-2-RF Specific Problems scales (Method 2). **b,** Lesion masks are mapped onto normative Human Connectome Project (HCP) tractography and Brain Genomics Superstruct Project (GSP) resting-state functional imaging. Structural disconnection (SDC) features summarize regional mean counts of lesion-intersecting streamlines. Functional disconnection (FDC) features summarize normative functional connectivity (FC) between lesion locations and brain regions. Each representation contains 116 regional features (Methods 3 and 4). Both mapping examples use the same patient lesion. **c,** Regularized canonical correlation analysis (rCCA) models use SDC, FDC, or combined features and are evaluated across 1,000 random splits into 120 training and 40 test patients, with parameters tuned by fivefold cross-validation repeated ten times within each training set (Method 6). The loadings (fitted coefficients) combine brain features into brain scores and behavioral measures into behavior scores. **d,** Cortical loading maps are compared with Allen Human Brain Atlas (AHBA) gene expression data using partial least squares (PLS) regression, followed by functional annotation of bootstrap-stable genes. Cortical loading maps are also compared with ten normative positron emission tomography (PET) receptor or transporter maps using spatial correlations (Method 11).

## Results

### Patient characteristics

The study included 160 patients with focal brain lesions (77 female and 83 male), with a mean age of 51.2 ± 14.0 years at lesion imaging (Method 1). Lesion etiologies included ischemic stroke, hemorrhagic stroke, surgical resection, trauma, and other causes (Supplementary Table S1). Lesion overlap is shown in Supplementary Fig. S1a. For validation, we examined 78 additional patients from the same registry (34 female and 44 male; mean age, 52.9 ± 14.0 years) with incomplete MMPI-2-RF responses (Supplementary Table S1).

### Separate structural and functional network models characterize brain–behavior dimensions

We first applied rCCA separately to SDC features (structural network model) and FDC features (functional network model) to examine their associations with the 23 MMPI-2-RF Specific Problems scales. Each canonical dimension (CD) comprised weighted brain and behavior scores for each patient. Their out-of-sample correlation, averaged across 1,000 random splits of the cohort into training and test patients, quantified the strength of the brain–behavior association (Methods 5 to 7). The stability of brain and behavior loadings across the training sets was assessed using the intraclass correlation coefficient (ICC, Method 8). Both models identified a significant dimension with a somato-cognitive profile (CD1), and the functional network model also identified a significant dimension with a social-behavioral profile (CD2) (Figs. 2 and 3).

**Figure 2.**
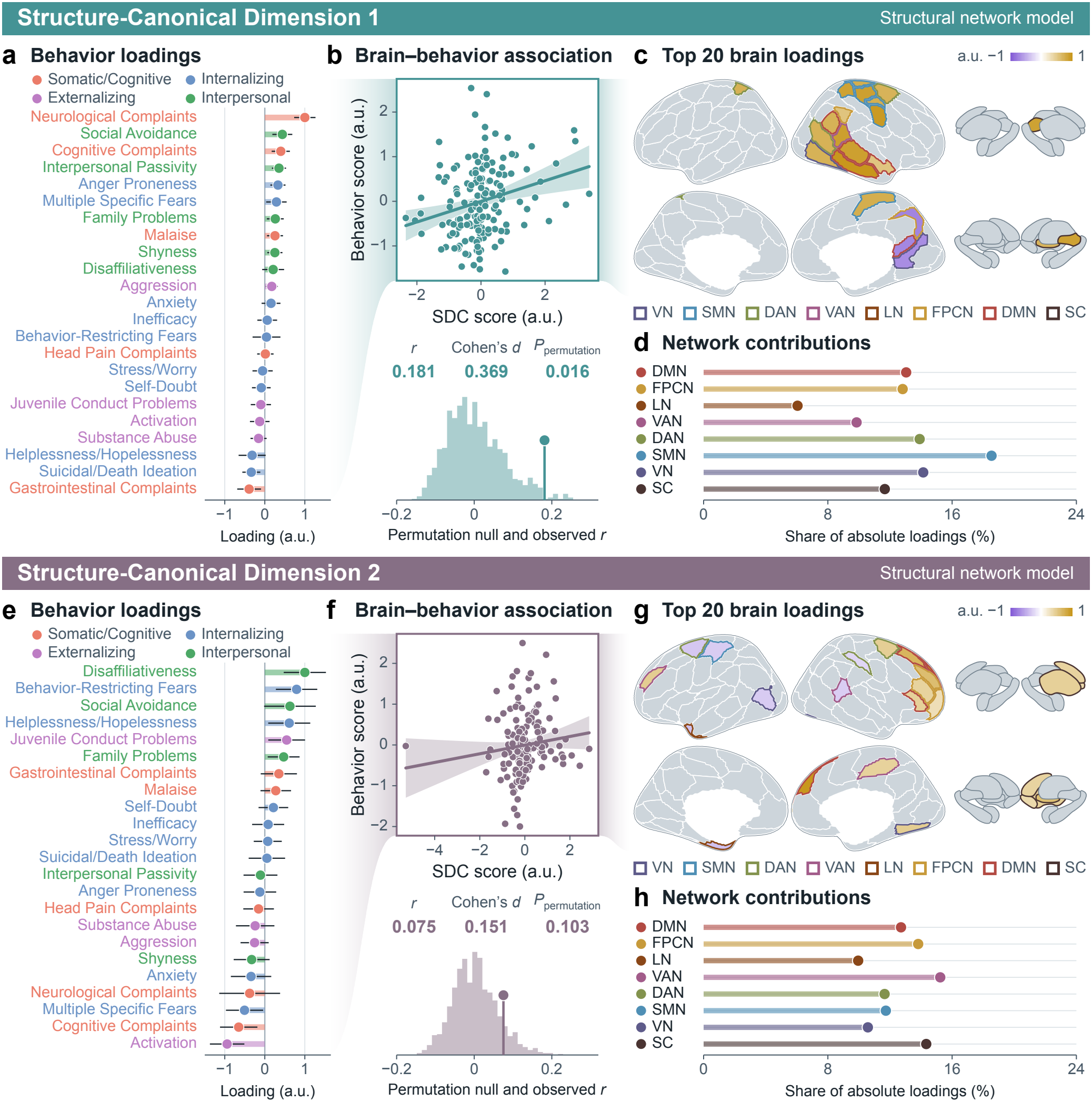
Canonical dimensions mapping structural disconnection features to multidimensional MMPI-2-RF behavioral profiles. **a,e**, Behavior loadings on the 23 MMPI-2-RF Specific Problems scales for canonical dimensions (CDs) 1 and 2, respectively. Dots show the mean and error bars the standard deviation across the 1,000 training sets (120 patients each), scaled to the largest absolute mean loading. Colors denote MMPI-2-RF domains. Loadings and scores are shown in arbitrary units (a.u.). **b,f**, Correlations between SDC scores and behavior scores for CD1 and CD2, respectively, across 160 patients. Each point shows one patient’s brain and behavior scores averaged across the test sets that included the patient. Lines show linear fits with 95% confidence intervals. The printed *r* is the mean of the 1,000 test set correlations (40 patients each), from which Cohen’s *d* was derived. Histograms show null distributions from 1,000 permutations that repeated parameter tuning. *P*_permutation_ values are one-sided. **c,g**, Loading maps for CD1 and CD2, respectively, from the model fitted to all patients, scaled to the largest absolute loading of each dimension. Colored regions are the 20 structural brain features with the largest absolute mean loadings across the training sets (Supplementary Table S2). Border colors denote the visual network (VN), somatomotor network (SMN), dorsal attention network (DAN), ventral attention network (VAN), limbic network (LN), frontoparietal control network (FPCN), default mode network (DMN), and subcortical regions (SC). **d,h**, The relative contribution of each network and SC for CD1 and CD2, respectively, calculated as its mean absolute loading in the model fitted to all patients and expressed as a percentage of the sum across the eight groups (Method 9).

**Figure 3.**
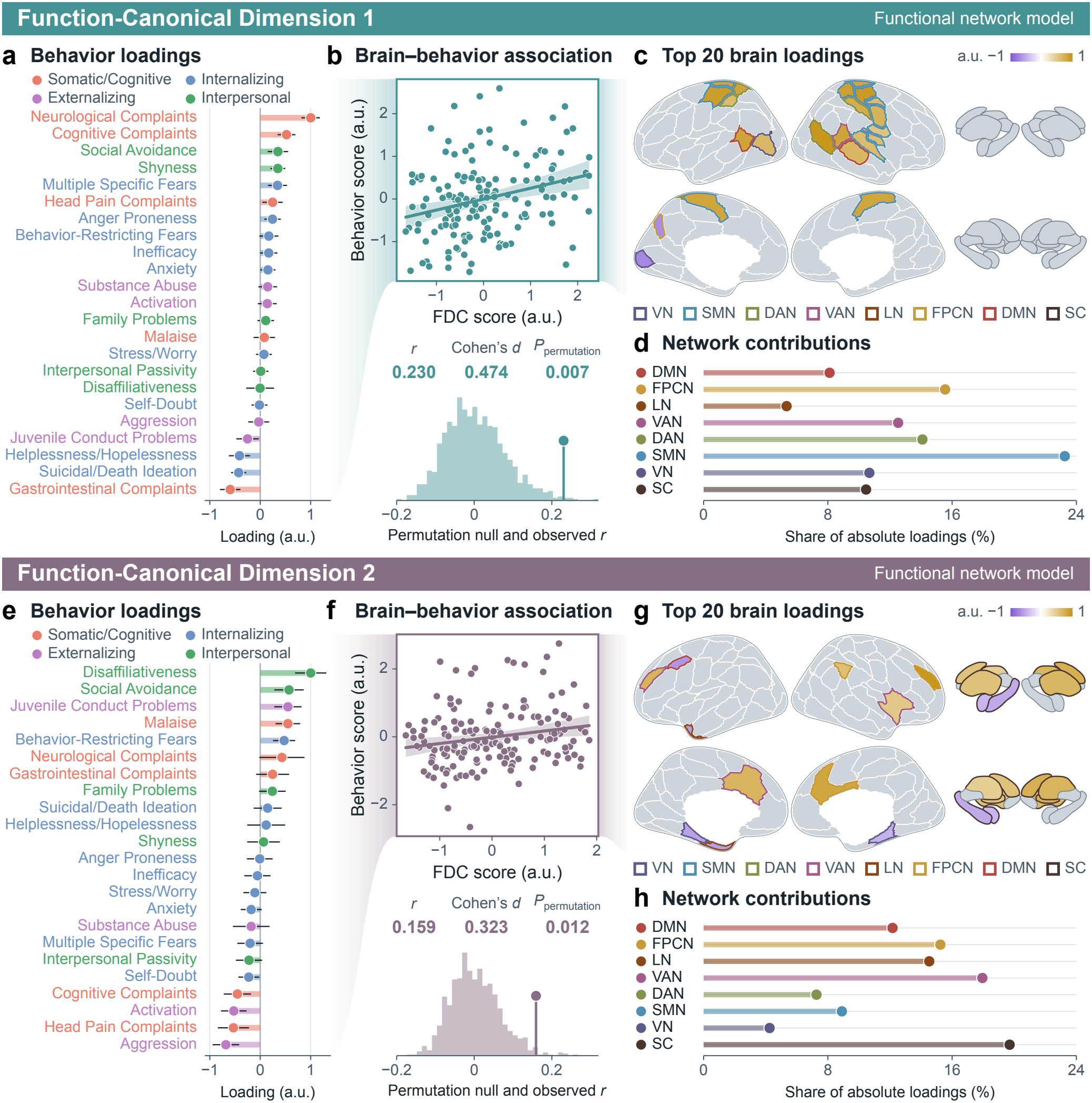
Canonical dimensions mapping functional disconnection features to multidimensional MMPI-2-RF behavioral profiles. **a,e**, Behavior loadings on the 23 MMPI-2-RF Specific Problems scales for CD1 and CD2, respectively. Dots show the mean and error bars the standard deviation across the 1,000 training sets (120 patients each), scaled to the largest absolute mean loading. **b,f**, Correlations between FDC scores and behavior scores for CD1 and CD2, respectively, across 160 patients. Each point shows one patient’s brain and behavior scores averaged across the test sets that included the patient. Lines show linear fits with 95% confidence intervals. The printed *r* is the mean of the 1,000 test set correlations (40 patients each), from which Cohen’s *d* was derived. Histograms show null distributions from 1,000 permutations that repeated parameter tuning. *P*_permutation_ values are one-sided. **c,g**, Loading maps for CD1 and CD2, respectively, from the model fitted to all patients, scaled to the largest absolute loading of each dimension. Colored regions are the 20 functional brain features with the largest absolute mean loadings across the training sets (Supplementary Table S3). **d,h**, The relative contribution of each network and SC for CD1 and CD2, respectively, calculated as its mean absolute loading in the model fitted to all patients and expressed as a percentage of the sum across the eight groups (Method 9).

#### Structural network model

CD1 showed a somato-cognitive behavioral profile (Fig. 2 a) and a significant positive canonical correlation (canonical *r* = 0.181, *P*_permutation_ = 0.016, Cohen’s *d* = 0.369, brain ICC = 0.601, behavior ICC = 0.617, Fig. 2 b). The associated structural disconnections predominantly involved perirolandic, temporal, parietal, and posterior thalamic regions (Fig. 2 c and Supplementary Table S2), and the somatomotor network made the largest contribution at the network level (Fig. 2 d and Method 9). CD2 showed a social-behavioral profile (Fig. 2 e), but its positive canonical correlation was not significant (canonical *r* = 0.075, *P*_permutation_ = 0.103, Cohen’s *d* = 0.151, brain ICC = 0.471, behavior ICC = 0.518, Fig. 2 f). The associated structural disconnections involved frontal regions, most prominently in the default mode network, and subcortical structures (Fig. 2 g), whereas the ventral attention network made the largest contribution at the network level (Fig. 2 h).

#### Functional network model

As in the structural network model, CD1 showed a somato-cognitive behavioral profile (Fig. 3 a) and a significant positive canonical correlation (canonical *r* = 0.230, *P*_permutation_ = 0.007, Cohen’s *d* = 0.474, brain ICC = 0.758, behavior ICC = 0.758, Fig. 3 b). Its largest brain loadings were predominantly in the somatomotor and dorsal attention networks (Fig. 3 c and Supplementary Table S3), and the somatomotor network also made the largest contribution at the network level (Fig. 3 d). CD2 showed a social-behavioral profile (Fig. 3 e), and its positive canonical correlation was also significant (canonical *r* = 0.159, *P*_permutation_ = 0.012, Cohen’s *d* = 0.323, brain ICC = 0.711, behavior ICC = 0.681, Fig. 3 f). This dimension involved subcortical structures and frontoparietal control and ventral attention regions (Fig. 3 g), with subcortical regions making the largest contribution at the network level (Fig. 3 h).

Together, the separate structural and functional analyses yielded broadly similar somato-cognitive and social-behavioral profiles, with the clearest evidence for the social-behavioral dimension in the functional network model.

### Combined structural and functional network model identifies two brain–behavior dimensions

To determine how structural and functional disconnection jointly related to multidimensional behavioral profiles, we applied rCCA to the concatenated SDC and FDC features. This combined model identified two significant brain–behavior dimensions: Somato-Cognitive Compromise (CD1; canonical *r* = 0.282, *P*_permutation_ = 0.003, Cohen’s *d* = 0.587, brain ICC = 0.731, behavior ICC = 0.772, Fig. 4 a–d) and Social-Behavioral Dysregulation (CD2; canonical *r* = 0.120, *P*_permutation_ = 0.040, Cohen’s *d* = 0.243, brain ICC = 0.580, behavior ICC = 0.641, Fig. 4 e–h). All five significant associations survived false discovery rate (FDR) correction across the three models and two dimensions. In a post hoc leave-one-out sensitivity analysis, the correlations in all three models remained positive after excluding each patient in turn from all test sets (structural: *r* = 0.157 to 0.194 for CD1 and 0.062 to 0.091 for CD2; functional: 0.213 to 0.251 and 0.142 to 0.176; combined: 0.260 to 0.297 and 0.102 to 0.135). When each patient’s scores were averaged across test sets, positive brain–behavior correlations were also observed within both gender groups for each dimension (*r* = 0.153 to 0.346; Supplementary Fig. S2 and Method 7).

**Figure 4.**
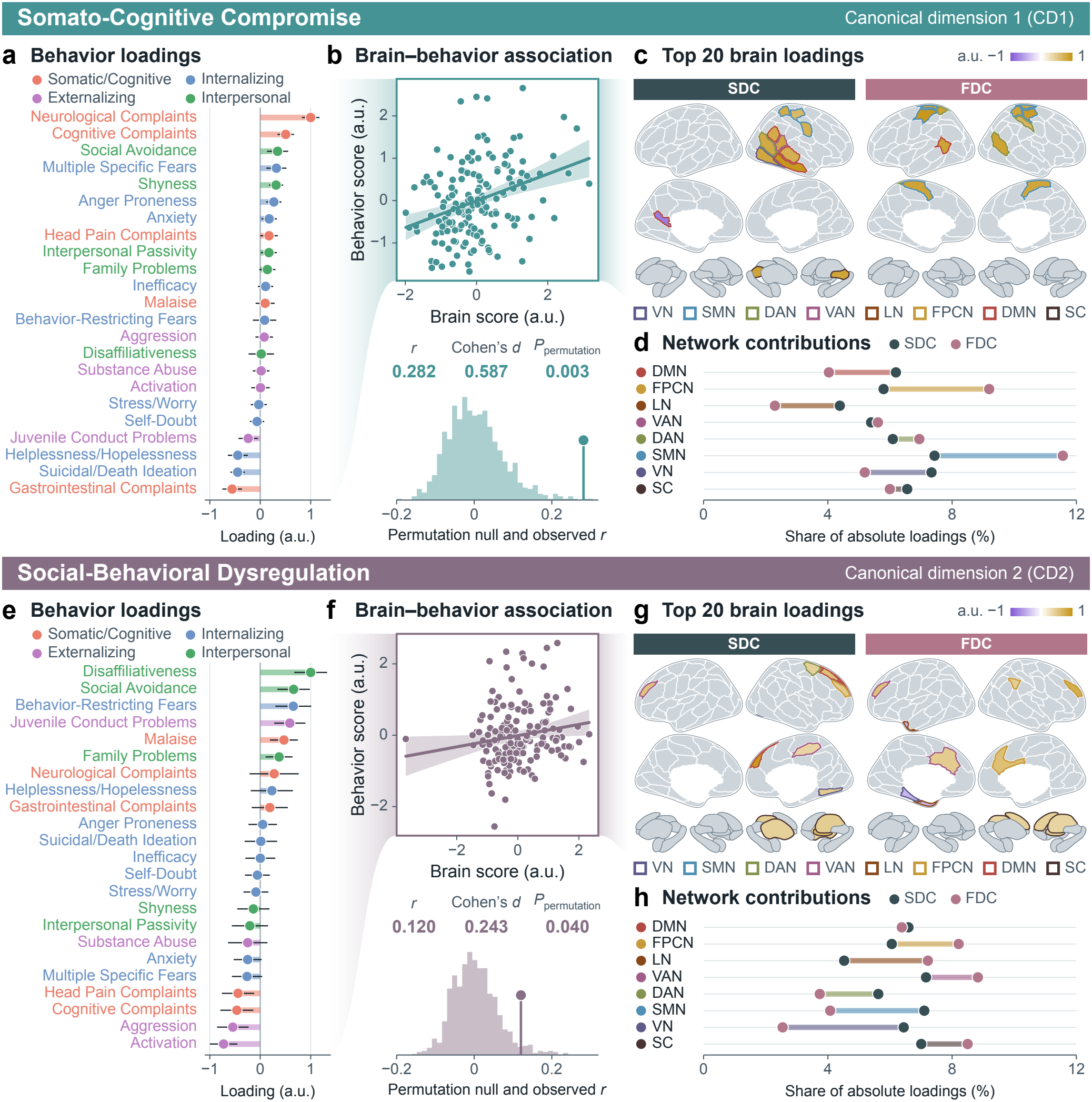
Combined canonical dimensions integrating SDC and FDC features. **a,e**, Behavior loadings on the 23 MMPI-2-RF Specific Problems scales for Somato-Cognitive Compromise (CD1) and Social-Behavioral Dysregulation (CD2), respectively. Dots show the mean and error bars the standard deviation across the 1,000 training sets (120 patients each), scaled to the largest absolute mean loading. **b,f**, Correlations between combined brain scores and behavior scores for the Somato-Cognitive Compromise and Social-Behavioral Dysregulation dimensions, respectively, across 160 patients. Each point shows one patient’s brain and behavior scores averaged across the test sets that included the patient. Lines show linear fits with 95% confidence intervals. The printed *r* is the mean of the 1,000 test set correlations (40 patients each), from which Cohen’s *d* was derived. Histograms show null distributions from 1,000 permutations that repeated parameter tuning. *P*_permutation_ values are one-sided. **c,g**, Loading maps for Somato-Cognitive Compromise and Social-Behavioral Dysregulation, respectively, from the model fitted to all patients, scaled to the largest absolute loading of each dimension and shown separately for SDC and FDC. Colored regions are the 20 brain features, selected from all 232 SDC and FDC features, with the largest absolute mean loadings across the training sets (Supplementary Table S4). **d,h**, The relative contribution of structural versus functional modalities to each network and SC for Somato-Cognitive Compromise and Social-Behavioral Dysregulation, respectively, calculated as the mean absolute loading of each modality in the model fitted to all patients and expressed as a percentage of the sum across both modalities (Method 9).

#### Somato-Cognitive Compromise

This dimension showed the largest positive behavior loadings on Neurological Complaints and Cognitive Complaints, followed by smaller loadings of similar size on Social Avoidance, Multiple Specific Fears, and Shyness. The largest negative loadings were on Gastrointestinal Complaints, Suicidal/Death Ideation, and Helplessness/Hopelessness (Fig. 4 a). Of the top 20 brain features, 11 were structural and 9 were functional (Supplementary Table S4). Functional loadings were led by the somatomotor network and also involved the dorsal attention network and a left middle temporal region of the default mode network, whereas structural loadings involved temporal, perirolandic, and parietal regions, together with the posterior thalamus (Fig. 4 c). At the network level, the somatomotor network made the largest contribution in both modalities (Fig. 4 d and Method 9).

#### Social-Behavioral Dysregulation

This dimension showed the largest positive behavior loadings on Disaffiliativeness, Social Avoidance, and Behavior-Restricting Fears, and the largest negative loadings on Activation, Aggression, and Cognitive Complaints (Fig. 4 e). Of the top 20 brain features, 10 were structural and 10 were functional. Structural loadings involved frontal regions, most prominently in the default mode network, as well as subcortical structures including the pallidum, anterior thalamus, and putamen. Functional loadings involved frontoparietal control and ventral attention regions, with a substantial subcortical contribution at the network level (Fig. 4 g,h).

To determine whether the behavioral contrasts identified by rCCA could be attributed to negative correlations among the original behavioral measures, we examined correlations between MMPI-2-RF scales (Supplementary Fig. S3a). Several scales with opposite-signed loadings were positively correlated across patients. Correlations between each scale and the behavior scores are shown in Supplementary Fig. S4. Patients’ mean scores across test sets were also nearly uncorrelated between the two dimensions (brain: *r* = 0.058; behavior: *r* = −0.032; Supplementary Fig. S5). Together, these findings indicate that the canonical dimensions captured different patterns of brain-associated behavioral variation that did not simply reflect negative correlations among the original behavioral measures.

### Behavioral profiles converge across structural and functional network patterns

To assess correspondence in behavioral profiles and spatial network patterns, we compared full-sample canonical loadings across the separate and combined models (Method 8). Between the structural and functional network models, behavior loadings were strongly correlated (CD1: *r* = 0.845, *P*_permutation_ = 0.030; CD2: *r* = 0.756, *P*_permutation_ = 0.044; Fig. 5 a), whereas regional brain loadings were moderately correlated (CD1: *r* = 0.593, *P*_permutation_ = 0.024; CD2: *r* = 0.450, *P*_permutation_ = 0.058). The combined model’s behavior loadings were strongly correlated with those of the structural and functional network models (*r* = 0.885 to 0.980), as were its brain loadings within each modality (*r* = 0.920 to 0.988; Fig. 5 a). Within the combined model, structural and functional features had similar overall loading magnitudes for both Somato-Cognitive Compromise (functional: 50.8%; structural: 49.2%) and Social-Behavioral Dysregulation (functional: 49.5%; structural: 50.5%) (Fig. 5 b and Method 9).

**Figure 5.**
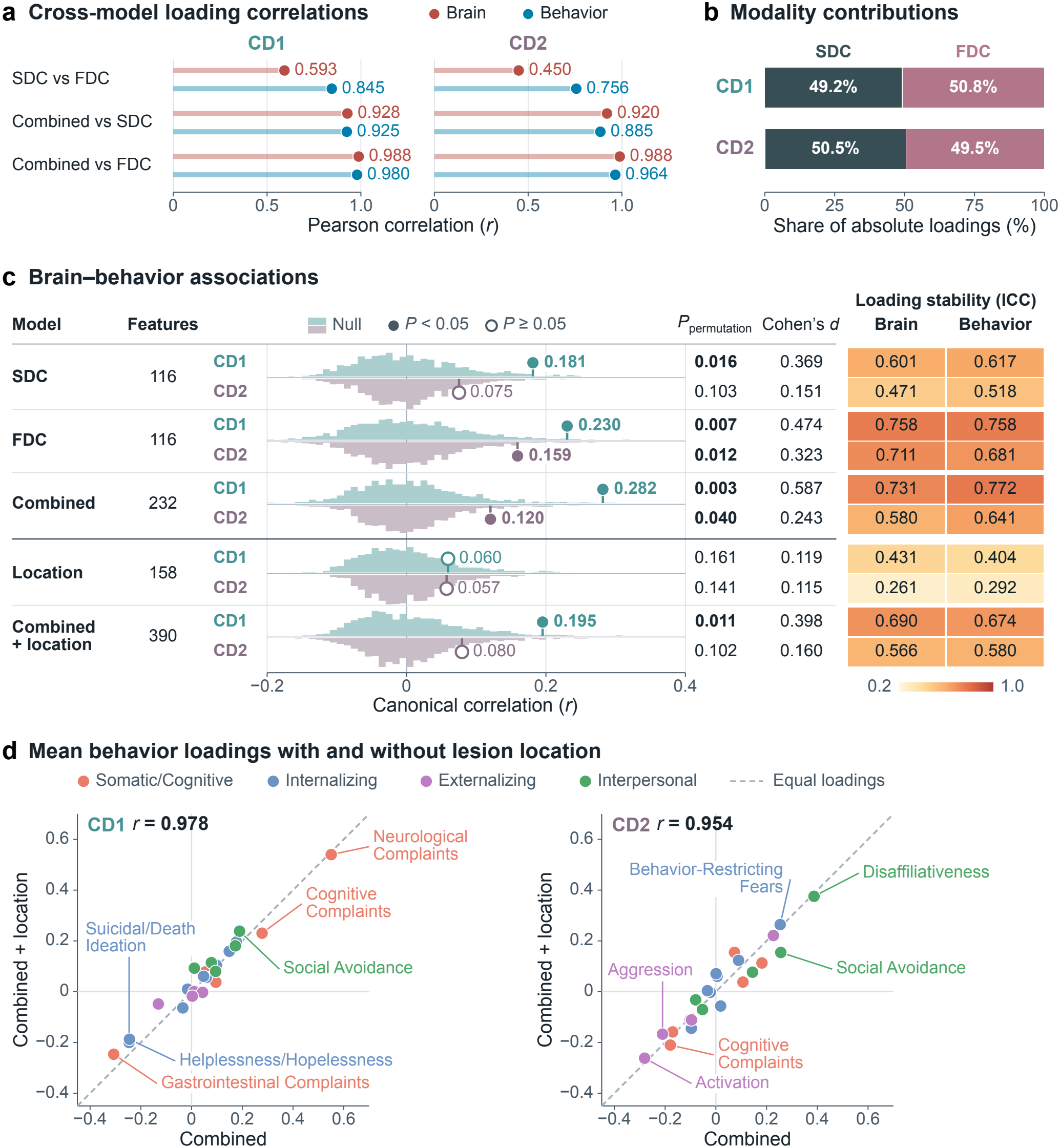
Brain–behavior associations and loading patterns across network and lesion location models. **a**, Pearson correlations of brain loadings (116 regions) and behavior loadings (23 scales) between the SDC, FDC, and combined models for CD1 and CD2, each fitted to all patients. SDC and FDC signs were aligned with the combined model using behavior loadings. Comparisons with the combined model used its brain loadings from the same modality (Method 8). **b**, Relative contribution of structural and functional modalities to the combined model for each dimension, calculated by summing the network contributions in Fig. 4 d,h within each modality. **c**, Correlations between brain and behavior scores across 160 patients for five rCCA models. Each location feature represents the proportion of a brain region or white matter tract damaged by the lesion (116 regions and 42 tracts). Dots mark the observed canonical correlations (means of the 1,000 test set correlations). Histograms show null distributions from 1,000 permutations that repeated parameter tuning. Cohen’s *d* was derived from the observed correlation. *P*_permutation_ values are one-sided. The intraclass correlation coefficient (ICC) measures the stability of brain and behavior loadings across the 1,000 training sets. **d**, Mean behavior loadings from the combined model with and without location features. Each point represents one of the 23 MMPI-2-RF Specific Problems scales. Behavior loading vectors were normalized to unit L2 norm within each training set and then averaged across the 1,000 training sets. Labels identify the three largest positive and three most negative mean loadings in the model without location features. Pearson correlations are calculated across scales.

Together, these findings show that structural and functional disconnection were associated with similar multidimensional behavioral profiles and that their spatial network patterns were moderately correlated. The combined model largely retained each modality’s spatial pattern.

### Lesion location alone does not identify significant brain–behavior dimensions

Because SDC and FDC were derived from the same lesions, we next asked whether lesion location alone could capture these brain–behavior associations. For each lesion, we measured the proportion of tissue damaged in each of the 116 brain regions used for the network features and in each of 42 white matter tracts (Method 10). Location features alone did not identify significant brain–behavior dimensions (Fig. 5 c). When location features were added to the combined model, both brain–behavior correlations were lower (Somato-Cognitive Compromise: *r* = 0.195, *P*_permutation_ = 0.011; Social-Behavioral Dysregulation: *r* = 0.080, *P*_permutation_ = 0.102; Fig. 5 c). The behavioral profiles nevertheless remained similar, with highly correlated mean behavior loadings from the combined model with and without location features (Somato-Cognitive Compromise: *r* = 0.978; Social-Behavioral Dysregulation: *r* = 0.954; Fig. 5 d).

### Normative molecular correspondence of lesion-derived network patterns

To investigate the molecular characteristics associated with the identified brain–behavior dimensions, we examined the spatial correspondence of structural and functional cortical patterns from the combined model with normative regional gene expression from the Allen Human Brain Atlas (AHBA). The FDC map of Somato-Cognitive Compromise showed significant correspondence with regional gene expression after accounting for spatial autocorrelation using spin tests, with FDR correction across the SDC and FDC maps within each dimension (*r* = 0.665, *P*_spin_ = 0.019, *P*_FDR_ = 0.039, Method 11). In contrast, transcriptomic correspondence was not significant for the FDC map of Social-Behavioral Dysregulation (*r* = 0.539, *P*_spin_ = 0.081) or for either SDC map (*P*_spin_ *>* 0.26) (Fig. 6 a–c). In exploratory enrichment analyses, genes with stable contributions to the transcriptomic pattern associated with the FDC map of Somato-Cognitive Compromise were enriched for biological processes, including synapse organization and mitochondrial respiration (Fig. 6 d–f).

**Figure 6.**
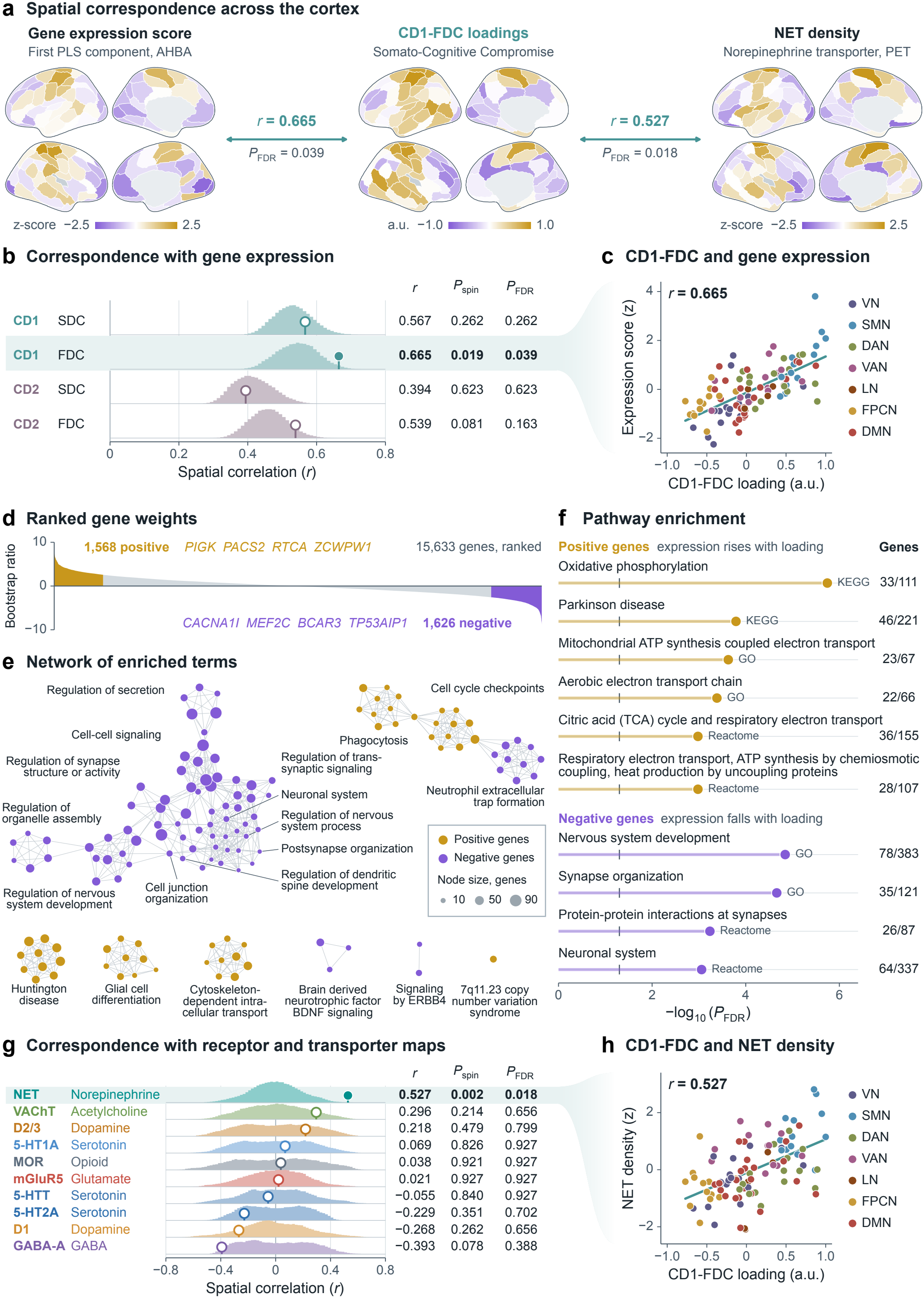
Normative molecular correspondence of lesion-derived network features. **a**, Cortical maps of the FDC loadings for Somato-Cognitive Compromise from the combined model fitted to all patients (CD1-FDC), the AHBA gene expression scores derived via PLS regression for this loading map, and normative norepinephrine transporter (NET) density. Gene expression scores and NET density are shown as z-scores across the 99 cortical parcels, and values beyond ±2.5 take the end colors. The parcel with incomplete AHBA coverage is shown in gray. Arrows show the spatial correlations between maps, with spin test *P* values after false discovery rate (FDR) correction as in **b** and **g**. **b**, Spatial correlations between regional brain loadings from the combined model and gene expression scores for SDC and FDC maps across both dimensions. Histograms show null distributions from 100,000 spherical rotations of the cortical loading maps (two-sided spin tests). Null correlations are positive because the PLS model was refitted in each rotation. Circles mark the observed correlations and are filled where *P*_FDR_ *<* 0.05, with FDR correction across the SDC and FDC maps within each dimension. **c**, CD1-FDC loadings and gene expression scores across the 99 cortical parcels. The line shows the linear fit. **d**, Ranked bootstrap ratios (the PLS gene weight divided by its standard error across 1,000 bootstrap resamples) for the 15,633 genes contributing to the PLS gene expression pattern of the CD1-FDC map. Genes with *P*_FDR_ *<* 0.05 were considered stable and are shown in color. Positive and negative genes are those with higher and lower expression, respectively, in parcels with higher CD1-FDC loadings. The four genes with the largest positive ratios and the four with the largest negative ratios are named. **e**, Metascape enrichment network generated jointly from the positive and negative stable gene sets. Each node represents an enriched term, and edges connect terms with a similarity greater than 0.3. Labels give the representative term of each cluster. Distances between unconnected groups are arbitrary. **f**, Pathway terms from the Gene Ontology (GO), Kyoto Encyclopedia of Genes and Genomes (KEGG), and Reactome databases enriched in the positive and negative stable gene sets (hypergeometric tests, FDR-corrected within each database and gene set). No more than the two most significant terms with *P*_FDR_ *<* 0.05 are shown per database and gene set. Vertical ticks mark *P*_FDR_ = 0.05, and numbers on the right are the overlapping genes and the analyzed genes in each term. **g**, Spatial correlations between CD1-FDC loadings and ten normative PET receptor or transporter maps: dopamine D1 and D2/3 receptors, serotonin transporter (5-HTT), serotonin 1A (5-HT1A) and 2A (5-HT2A) receptors, NET, gamma-aminobutyric acid type A receptor (GABA-A), metabotropic glutamate receptor 5 (mGluR5), mu opioid receptor (MOR), and vesicular acetylcholine transporter (VAChT). Histograms and circles are as in **b**, with FDR correction across the ten maps. Results for the SDC and FDC maps of both dimensions are listed in Supplementary Table S5. **h**, CD1-FDC loadings and NET density across the 99 cortical parcels, shown as in **c**._

We next examined the spatial correspondence of the structural and functional patterns with ten normative positron emission tomography (PET) receptor or transporter maps (Fig. 6 g and Method 11). The FDC map of Somato-Cognitive Compromise showed a significant positive correlation with cortical norepinephrine transporter (NET) density (*r* = 0.527, *P*_spin_ = 0.002, *P*_FDR_ = 0.018) (Fig. 6 a,h). No other receptor or transporter comparison with the FDC maps met the FDR-corrected significance threshold, including those for Social-Behavioral Dysregulation, and neither SDC map was significantly correlated with any of the ten maps (all *P*_spin_ *>* 0.09; Supplementary Table S5). Together, these analyses identified significant transcriptomic correspondence and a positive NET association only for the functional cortical pattern of Somato-Cognitive Compromise.

### Brain–behavior associations are validated in additional patients

To test whether the associations extended beyond the study cohort, we applied the models fitted to all 160 patients to the 78 additional patients without refitting and estimated their behavior scores from the answered MMPI-2-RF items (Method 12). In the combined model, brain and behavior scores were positively correlated for both Somato-Cognitive Compromise (*r* = 0.265, *P*_permutation_ = 0.012, Cohen’s *d* = 0.550) and Social-Behavioral Dysregulation (*r* = 0.191, *P*_permutation_ = 0.048, Cohen’s *d* = 0.389) (Supplementary Fig. S6a,d). As in the study cohort, both dimensions were also significant in the functional network model, whereas only CD1 was significant in the structural network model (Supplementary Fig. S6b,e).

Regional maps of the associations with the combined behavior scores were similar between the two groups for Somato-Cognitive Compromise in both SDC (*r* = 0.697, *P*_permutation_ = 0.013) and FDC (*r* = 0.783, *P*_permutation_ = 0.034). For Social-Behavioral Dysregulation, they were similar in FDC (*r* = 0.714, *P*_permutation_ = 0.046) but not in SDC (*r* = −0.001, *P*_permutation_ = 0.498) (Supplementary Fig. S6c,f). In the additional patients, the FDC map of Somato-Cognitive Compromise also correlated with the gene expression scores (*r* = 0.564, *P*_spin_ = 0.006) and NET density (*r* = 0.496, *P*_spin_ *<* 0.001).

## Discussion

In this cohort of patients with focal brain lesions, we identified two brain–behavior dimensions: Somato-Cognitive Compromise and Social-Behavioral Dysregulation. The structural and functional network models identified similar behavioral profiles, and their spatial network patterns were moderately correlated. The combined model largely retained each modality’s pattern. The associations for both dimensions were also validated in additional patients from the same registry. Molecular analyses further revealed significant spatial correspondence with regional gene expression and norepinephrine transporter density for the functional cortical pattern of Somato-Cognitive Compromise.

Prior lesion network mapping studies have identified distributed networks associated with specific symptoms or syndromes^1,8,27,28^. Dimensional models of psychopathology have identified broader patterns of variation among psychiatric symptoms^11,12^, including in patients with focal brain lesions^10^ and traumatic brain injury^13^. Building on these advances, we identified brain-associated behavioral dimensions by jointly modeling multimodal lesion-derived network features with multiple behavioral measures across distinct domains within individual patients, rather than examining them one at a time, as overall symptom severity, or through covariance among behavioral measures. Notably, both brain–behavior dimensions spanned multiple MMPI-2-RF domains, and even positively correlated measures within the same domain sometimes showed opposite-signed loadings, indicating that their different weightings did not simply reflect negative relationships between behavioral problems. These observations illustrate how integration of multimodal lesion-derived network mapping with a multivariate framework can reveal brain–behavior relationships across and within conventional clinical domains that are not directly captured by examining individual symptoms, complementing existing dimensional models of psychopathology.

A central finding was that structural and functional disconnection were associated with similar multidimensional behavioral profiles and that their spatial network patterns were moderately correlated. Previous lesion studies have reported differences in the associations of structural and functional disconnection with neurological outcomes^18,22^. Our findings extend these comparisons to broader neuropsychiatric and behavioral profiles. Importantly, the characteristic spatial patterns of both modalities were largely preserved when structural and functional features were modeled jointly. From a broader perspective, examining both structural and functional connectivity can help characterize the distributed networks associated with neuropsychiatric and behavioral problems following focal brain damage.

The convergence of behavioral profiles across structural and functional network patterns may reflect the complex relationships between structural connectivity, functional organization, and behavior. Functional connectivity is shaped by both direct and indirect anatomical pathways, such that regions without direct structural connections can exhibit strong functional coupling^29^. Following focal brain damage, disruption of anatomical pathways can alter functional interactions beyond the directly disconnected regions^30^, while changes in connectivity between regions remote from the lesion have been described as connectional diaschisis^31^. Previous studies have also linked distributed patterns of structural disconnection and functional connectivity disturbances to deficits across multiple behavioral domains^32,33^. In this context, the structural and functional network patterns identified in our study may characterize different aspects of interconnected neural systems associated with similar behavioral profiles. However, the similarity of the behavioral profiles partly reflects the use of the same behavioral measures in the same patients. Shared anatomical information may also contribute because both network measures were derived from the same lesions. Nevertheless, lesion location features alone did not capture the identified brain–behavior associations, suggesting that mapping lesions onto normative connectomes can reveal behaviorally relevant patterns that are not apparent from the damaged regions and tracts alone.

A notable feature of the Somato-Cognitive Compromise dimension was the differentiation among somatic/cognitive complaints within a broader behavioral profile that also encompassed internalizing and interpersonal problems. In an earlier study of patients from the same registry, somatic complaints showed the greatest mean elevation among the broader MMPI-2-RF Restructured Clinical scales and formed a factor separate from internalizing symptoms^10^. This distinction was interpreted as potentially reflecting neurological symptoms rather than psychological distress, although voxel-based lesion–symptom mapping in that study did not identify specific lesion locations associated with these complaints. Our findings extend this work by identifying distributed network associations that differentiate among complaints within the somatic/cognitive domain. Specifically, neurological and cognitive complaints were weighted in the opposite direction to gastrointestinal complaints, which were weighted in the same direction as hopelessness and suicidal/death ideation. Loadings reflect how each measure contributes to the association with the brain pattern, rather than how the measures relate to one another. This opposite weighting therefore raises the possibility that different types of somatic complaints have different relationships with lesion-derived networks, even when they are positively correlated across patients. In both modalities, the associated network pattern prominently involved the somatomotor network, and the functional pattern also involved the dorsal attention network. These networks support bodily sensation, movement, and attentional processing^34^. Their involvement is consistent with the neurological and cognitive characteristics of this dimension and provides a network-level perspective on the heterogeneity of somatic and cognitive complaints in patients with focal brain lesions.

Social-Behavioral Dysregulation was characterized by a combination of interpersonal difficulties, fear-related behavioral restriction, and externalizing tendencies, with social avoidance and behavior-restricting fears weighted in the opposite direction to activation and aggression. Notably, behavior-restricting fears and anxiety showed opposite-signed loadings despite both belonging to the internalizing domain, suggesting that they may relate differently to lesion-derived networks. The associated structural network pattern included the pallidum and putamen, which are components of cortico-basal ganglia circuits involved in reward processing and motivational drive^35^. The associated functional network pattern included frontoparietal regions that are often implicated in cognitive and inhibitory control^36^. The involvement of these systems raises the possibility that the behavioral characteristics of this dimension relate to interactions between motivational and regulatory processes. Prior lesion network studies have identified networks associated with aggression^3^ and criminality^5^ as individual outcomes. Our findings extend this work by situating externalizing tendencies within a broader behavioral dimension that also encompasses emotional and interpersonal functioning.

The molecular associations provide additional biological context for the functional network pattern of Somato-Cognitive Compromise. Genes associated with this pattern were enriched for biological processes involving synapse organization and mitochondrial respiration, suggesting spatial relationships with molecular features relevant to neuronal communication and cellular energy metabolism. Previous evidence has linked cortical norepinephrine transporter distributions to integrative brain functions requiring coordination across distributed brain regions^26^. Given this evidence, the positive spatial association of this pattern with norepinephrine transporter density raises the possibility that noradrenergic organization is relevant to the somatic and cognitive characteristics of this dimension. The molecular correspondence, observed only for this functional cortical pattern, motivates further investigation of whether different brain–behavior dimensions have different molecular correlates. These analyses provide a basis for developing hypotheses about the cellular and neurochemical processes associated with multidimensional brain–behavior relationships.

Several aspects of the study design support the robustness of these findings. Standardized assessment of 160 patients on 23 MMPI-2-RF Specific Problems scales^37^ captured behavioral variation across multiple clinical domains. Deriving structural and functional network features from the same lesions provided a common basis for comparing the two modalities. Brain–behavior correlations were calculated in patients excluded from model fitting and averaged across 1,000 random training–test splits, reducing dependence on any single division of the cohort. Permutation testing repeated the full procedure, including parameter tuning, and preserved the lesion-derived feature matrix, so that the null distribution retained the network structure imposed by the normative connectomes.

Several limitations warrant consideration and inform future directions. First, MMPI-2-RF measurements before lesion onset were unavailable, precluding direct assessment of behavioral changes following focal brain damage. Moreover, the MMPI-2-RF Specific Problems scales capture self-reported complaints, symptoms, and behavioral tendencies rather than objective neurological or cognitive deficits or clinically established psychiatric diagnoses. Longitudinal studies incorporating complementary clinical and behavioral assessments could better characterize the relationship between focal brain damage and changes across behavioral domains. Second, SDC and FDC features were estimated using normative connectomes rather than patient-specific connectivity measurements. These estimates may partly reflect properties of the reference connectomes^38^ and do not directly quantify connectivity changes following focal brain damage. Similarly, the molecular analyses characterized spatial correspondence with normative molecular maps rather than molecular alterations in individual patients. Future studies with patient-specific multimodal imaging could quantify individual connectivity variation more directly. Third, the cohort comprised patients with focal brain lesions, predominantly stroke and surgical resection. Whether similar brain–behavior dimensions can be identified in patients with diffuse neurological conditions or primary psychiatric disorders remains to be established.

In summary, this study extends lesion network mapping beyond individual symptoms and clinical syndromes, advancing a multidimensional and multimodal understanding of neuropsychiatric and behavioral functioning in patients with focal brain lesions. Previous studies have linked lesion-derived networks to therapeutic stimulation targets^39,40^ and identified distinct stimulation circuits associated with different symptom profiles^41^. Building on this work, our findings may inform future neuromodulation research investigating how modulation of distributed brain networks influences multidimensional neuropsychiatric and behavioral profiles.

## Methods

### Method 1. Participants

The study comprised 160 patients with focal brain lesions from the Iowa Neurological Patient Registry^42^ who had answered at least 90% of the MMPI-2-RF items and had complete scores for all 23 Specific Problems scales. Patients with preexisting psychiatric disorders or intellectual disability were excluded. Structural imaging was obtained a median of 1.09 years after lesion onset (interquartile range, 0.58 to 3.45 years). MMPI-2-RF testing was completed a median of 2.66 years after lesion onset (interquartile range, 1.41 to 8.36 years). For validation, we examined 78 additional patients from the same registry who did not meet the 90% response criterion. Demographic and lesion characteristics are reported in Supplementary Table S1. Lesions were manually segmented on magnetic resonance imaging or computed tomography scans and mapped to Montreal Neurological Institute 152 (MNI152) space, and a neurologist reviewed the anatomical accuracy of each lesion mask, as described previously^16,42^. All participants provided written informed consent for their test data to be used in ongoing research, and the study was approved by the Institutional Review Board of the University of Iowa (protocol 200105018).

### Method 2. Clinical assessment

We used the 23 MMPI-2-RF Specific Problems scales^37^ to assess self-reported somatic/cognitive complaints, internalizing symptoms, externalizing tendencies, and interpersonal difficulties (Supplementary Table S6). Raw scores were converted to T scores using the conversion tables in the MMPI-2-RF Manual for Administration, Scoring, and Interpretation^43^ and analyzed as continuous measures in the multivariate models (Supplementary Fig. S3).

### Method 3. Normative structural disconnection feature computation

To estimate structural disconnection associated with each lesion, we used DSI Studio^44^ and procedures from the Lesion Quantification Toolkit^20^. Analyses used normative tractography from the Human Connectome Project 1065 (HCP-1065)^45^. This resource summarizes streamlines reconstructed from diffusion magnetic resonance imaging data from 1,065 healthy participants. For each binary lesion mask in 2-mm MNI152 space, we selected normative streamlines whose trajectories intersected the lesion. We then generated a voxelwise map recording the number of selected streamlines passing through each voxel. After resampling this map to a 2-mm grid, we calculated the mean voxel value within each of the 100 Schaefer cortical parcels^46^ and 16 Tian subcortical regions^47^. This yielded 116 SDC features per patient, each representing the mean density of lesion-intersecting normative streamlines within an atlas region (Supplementary Fig. S7).

### Method 4. Normative functional disconnection feature computation

We estimated normative functional connectivity patterns for each lesion using resting-state functional magnetic resonance imaging (fMRI) data from 1,000 healthy Brain Genomics Superstruct Project (GSP) participants^48^. We used the preprocessed release of these data (GSP1000 Preprocessed Connectome)^49^, in which preprocessing included global signal regression. All voxels in the binarized lesion mask served as the seed in every healthy reference participant. For each reference participant, the mean seed time series was correlated with every voxel time series in the MNI152 brain mask, producing a voxelwise functional connectivity map. Voxelwise correlations were averaged within each of the 116 regions of the volumetric MNI152 version of the atlas and Fisher *z*-transformed. The mean across healthy reference participants defined the normative connectivity value for each region. These 116 values constituted the FDC features^22^.

### Method 5. Regularized canonical correlation analysis

We used rCCA to identify linked multivariate dimensions between lesion-derived network features and behavioral measures. For each dimension, rCCA estimates one loading for every brain feature and behavioral measure, and the weighted sums of these measures give each patient a brain score and a behavior score. In this study, loadings refer to the fitted canonical coefficient vectors used to compute these scores. For centered brain and behavioral matrices **X** and **Y** with patients in rows, rCCA estimates canonical loading vectors **u** and **v** by maximizing projected cross-covariance under regularized variance constraints:

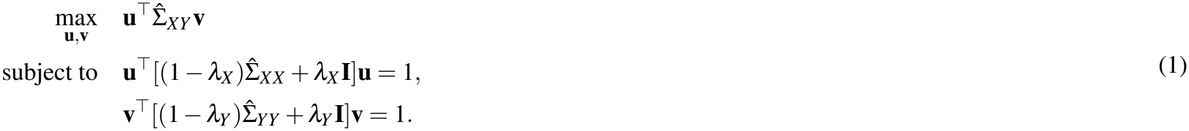

where Σ̂*_XX_* and Σ̂*_YY_* are the sample covariance matrices of the brain features and behavioral measures, respectively, Σ̂*_XY_* is the sample cross-covariance matrix, and **I** is an identity matrix of the appropriate dimension. The regularization parameters *λ_X_ , λ_Y_* ∈ [0, 1] control shrinkage of the brain and behavioral covariance matrices toward the identity to improve stability^50,51^. Subsequent canonical dimensions maximize the same objective subject to orthogonality with preceding loading vectors under the same regularized covariance matrices.

### Method 6. Model fitting and nested cross-validation

We fitted separate SDC and FDC models (116 features each) and a combined model to the 23 MMPI-2-RF scales using rCCA. For the combined model, we concatenated the two feature sets before preprocessing (232 features). To account for lesion burden, we regressed total lesion volume (the number of lesioned voxels in each binary 2-mm MNI152 mask) from both **X** and **Y** and then standardized each column.

To separate parameter tuning from performance estimation, we used nested cross-validation (Supplementary Fig. S8). We estimated out-of-sample performance across 1,000 random splits of the 160 patients into a training set of 120 patients and a test set of 40 patients, with the same splits used for all models. Within each training set, we repeated fivefold cross-validation across ten independent partitions to reduce the sensitivity of parameter selection to any single partition. The inner folds were stratified by quintiles of the first principal component of **Y**. In each random split and each inner fold, we estimated regression and standardization parameters in the training data and applied them to the held-out data.

We tuned the regularization parameters over a grid combining *λ_Y_* values of 0, 0.1*,…,* 1 with the same *λ_X_* values except 0 because each model had at least as many brain features as patients in an inner training set, leaving the brain covariance matrix singular without shrinkage. Each rCCA fit estimated ten canonical dimensions. We restricted tuning and testing to the first two, the only dimensions whose median inner cross-validation correlation across the grid was positive in more than 90% of the training sets for all three models. For each parameter pair, we matched inner fold components to a reference fitted on the entire training set with that pair and aligned their signs to the reference. The matching used the Hungarian algorithm^52^ to maximize the sum of absolute correlations between behavior loading vectors. Within each partition, we standardized brain and behavior scores in each validation fold using the corresponding training means and standard deviations, pooled scores across folds, and averaged the brain–behavior correlations of the two dimensions.

With 120 patients in each training set, inner cross-validation correlations are variable, and small differences between parameter pairs may not reflect better generalization. We therefore selected regularization parameters using the one-standard-error rule, which favors stronger regularization^53^. We identified the parameter pair with the highest mean across the ten partitions and estimated the standard error of this maximum as the standard deviation of its ten partition-specific values divided By √10. Among pairs whose mean was within one standard error of the maximum, we selected the largest *λ_X_* and then the largest *λ_Y_* , prioritizing stronger shrinkage of the more numerous brain features.

### Method 7. Out-of-sample scoring and statistical testing

In each training set, we refitted the model with the parameters selected in the inner loop and kept the refitted components in their fitted order. The brain and behavior scores of the test patients were standardized using the corresponding training means and standard deviations, and the brain–behavior correlation of each dimension was calculated within each test set. The reported out-of-sample canonical correlation (*r*) is the mean of these 1,000 test set correlations, and Cohen’s *d* was calculated from it as 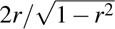.

To resolve sign differences across training sets, we used the full-sample fit as a common sign convention, orienting each of its first two dimensions so that the behavior loading of largest magnitude was positive. For each dimension, we reversed the sign of the loadings and scores in any training set whose behavior loadings correlated negatively with those of the full-sample fit. This step preserved the brain–behavior correlation within each test set.

To test whether positive correlations exceeded those expected by chance, we permuted the rows of **Y** 1,000 times, keeping **X** and the 1,000 random splits fixed. Each permutation repeated the full procedure in every split, including preprocessing, tuning across all ten inner partitions with the same selection rule, rCCA fitting, component alignment within training sets, and test set scoring. Each *P*_permutation_ was the proportion of permutations, including the observed data, with a mean test set correlation at least as large as that observed (one-sided). *P*_permutation_ *<* 0.05 was considered significant. FDR correction was also applied across the three models and two dimensions.

To assess whether the correlations depended on any single patient, we performed a leave-one-out sensitivity analysis. We removed each patient in turn from every test set that included the patient, recalculated the test set correlations without refitting the models, and averaged them across the 1,000 splits.

For analyses requiring one score per patient, we averaged each patient’s brain and behavior scores across the test sets that included the patient. These mean scores were used for the scatter plots and the correlations between dimensions and with individual MMPI-2-RF scales. To examine whether the associations were present in both gender groups, we calculated Pearson correlations between the patients’ mean combined brain and behavior scores within each group for each dimension. We compared these correlations between groups using a two-sided Fisher *r*-to-*z* test.

### Method 8. Loading stability and cross-model comparisons

Because loading magnitudes depend on the regularization parameters selected in each training set, we normalized each complete brain or behavior loading vector to unit L2 norm within each training set before all summaries across training sets. Stability was assessed using Pingouin’s single-measure absolute-agreement ICC1, with features as targets and training set fits as raters. We report means and standard deviations across training sets for behavior loadings (Figs. 2–4, panels a and e) and the top 20 brain features (Supplementary Tables S2–S4). Dimension labels were assigned according to the dominant MMPI-2-RF loadings.

For each model and dimension, we selected the 20 brain features with the largest absolute values of their mean loadings across training sets. For the brain maps, we took the loadings of these features from a separate fit to all 160 patients using parameters selected in the full sample. Full-sample loadings were used only for the sign convention, loading comparisons, anatomical visualization, network and modality summaries, molecular decoding, and validation in additional patients. In the nested cross-validation, they were excluded from parameter tuning, component matching, and the calculation of test set correlations. To examine the agreement between the full-sample fit and the training set fits, we correlated their loadings for the combined model (Supplementary Fig. S9).

For cross-model comparisons and display, we determined the orientation of each SDC and FDC dimension separately for full-sample fits and mean training set loadings. We oriented each dimension so that its behavior loadings correlated positively with those of the corresponding combined model dimension. The same sign adjustment was applied to the corresponding brain loadings and, for the training sets, to the paired brain and behavior scores.

To assess correspondence between models, we calculated Pearson correlations between full-sample loading vectors for each dimension across 23 scales or 116 regions. For regional comparisons with the combined model, we used only the 116 loadings from the same modality. Correlations with the combined model, which includes the features of both separate models, indicate how closely its loadings retained the pattern of each modality. Because the SDC and FDC models were fitted separately to the same behavioral data, we compared their four loading correlations with a paired permutation null. We applied each of the 1,000 row permutations of **Y** from the permutation tests to the SDC, FDC, and combined models together, repeated the full-sample parameter selection and fits, oriented the SDC and FDC dimensions as described above, and recalculated the SDC–FDC correlations. Each *P*_permutation_ was the proportion of permutations, including the observed data, with a correlation at least as large as that observed (one-sided).

### Method 9. Network and modality contributions

To summarize the contribution of each network and modality to a dimension, we used all 116 regional loadings per modality from the full-sample models. Absolute loadings were averaged within each of seven cortical networks and the subcortical group, separately for SDC and FDC. Averaging within groups gave each group equal weight regardless of the number of regions it contained. Each mean was expressed as a percentage of the sum of all means in the same model (Fig. 2 d,h and Fig. 3 d,h), across both modalities in the combined model (Fig. 4 d,h). Summing these percentages within each modality gave its overall share (Fig. 5 b).

### Method 10. Lesion location models

To assess whether lesion location could account for the brain–behavior dimensions, we fitted two additional rCCA models. Following Petersen et al.^24^, we calculated the proportion of voxels damaged in each of 116 Schaefer-100 and Tian regions and 42 tracts of the XTRACT HCP maximum-probability atlas^54^. The tract atlas was resampled to the binary 2-mm lesion mask grid using nearest-neighbor interpolation. Individual regions and tracts were damaged in 2 to 71 patients (median 14; Supplementary Fig. S1b). The two models used the 158 location features alone or in combination with the 232 network features. Both followed the preprocessing, tuning, scoring, and permutation procedures in Methods 6 and 7. To compare the combined model with and without location features, we averaged unit-L2-normalized behavior loadings across training sets and calculated Pearson correlations between the two mean vectors across 23 scales for each dimension.

### Method 11. Transcriptomic and receptor map decoding

To characterize molecular correspondence, we compared cortical loading maps from the combined rCCA model with two normative molecular resources: the Schaefer-100 parcellated AHBA gene expression matrix^25,55^ and ten PET-derived receptor or transporter maps. The AHBA matrix was generated with abagen using reannotated probes, an intensity filtering threshold of 0.5, differential stability probe selection, donor-level probe aggregation, scaled robust sigmoid normalization for samples and genes, and mean donor aggregation within Schaefer-100 parcels. One parcel with incomplete AHBA coverage was excluded, yielding 99 cortical parcels and 15,633 genes.

For each of the four combined-model cortical maps (SDC and FDC loadings for each dimension), a separate one-component partial least squares (PLS) regression identified a weighted gene expression pattern that covaried with the cortical loadings. The standardized expression matrix served as the predictors and the corresponding loading vector as the response. Transcriptomic correspondence was quantified as the Pearson correlation between the PLS component’s regional gene expression score and the loading vector. To account for spatial autocorrelation, the cortical loading map was rotated and the PLS model was refitted in each of 100,000 spherical rotations, yielding a two-sided spin test *P* value (*P*_spin_)^56^. For transcriptomic correspondence, FDR correction was applied across the SDC and FDC maps within each dimension. Gene weight stability was evaluated using 1,000 parcel bootstrap resamples. The bootstrap ratio was defined as the gene weight divided by its bootstrap standard error. Two-sided bootstrap ratio *P* values were FDR-corrected across the 15,633 genes within each loading map, and genes with *P*_FDR_ *<* 0.05 were considered stable. For display, the sign of each PLS component was set so that correspondence between the regional brain loadings and gene expression scores was positive. Gene set labels followed this PLS sign convention.

To identify biological processes enriched among the bootstrap-stable genes, positive and negative gene sets from the FDC map of Somato-Cognitive Compromise were analyzed separately using the Gene Ontology (GO) Biological Process 2023, Kyoto Encyclopedia of Genes and Genomes (KEGG) 2021 Human, and Reactome 2022 gene set libraries. Enrichment was assessed using hypergeometric tests against the 15,633 genes in the AHBA matrix, with each gene set restricted to these genes. *P* values for terms with at least one overlapping gene were FDR-corrected separately within each library and gene set.

To group related enriched terms across the positive and negative gene sets, the two sets were also analyzed jointly using Metascape^57^. This analysis used the same 15,633 genes as a custom enrichment background, of which 15,456 mapped in Metascape, and queried KEGG Pathway, GO Biological Processes, Reactome Gene Sets, Canonical Pathways, CORUM, WikiPathways, and PANTHER Pathway. Because the combined list exceeded Metascape’s 3,000-gene limit, Metascape selected 965 genes supported by both list membership and enrichment evidence for the combined analysis. For each term, it reported the best *P* value across the individual and combined lists. Enrichment was assessed using cumulative hypergeometric tests with FDR correction. Terms with *P <* 0.01, at least three overlapping genes, and an enrichment factor (the ratio of observed to expected overlap counts) greater than 1.5 were retained and grouped by hierarchical clustering using kappa similarity greater than 0.3.

The ten PET maps were obtained through neuromaps and the normative neurotransmitter atlas curated by Hansen and colleagues^26,58^. These maps included dopamine D1 receptor ([^11^C]SCH23390), dopamine D2/3 receptor ([^11^C]FLB457), serotonin transporter (5-HTT) ([^11^C]DASB), serotonin 1A receptor (5-HT1A) ([^11^C]WAY-100635), and serotonin 2A receptor (5-HT2A) ([^18^F]altanserin). The remaining maps represented NET (S,S-[^11^C]O-methylreboxetine)^59^, the gamma-aminobutyric acid type A receptor (GABA-A) benzodiazepine binding site ([^11^C]flumazenil), metabotropic glutamate receptor 5 (mGluR5) ([^11^C]ABP688), mu opioid receptor (MOR) ([^11^C]carfentanil), and vesicular acetylcholine transporter (VAChT) ([^18^F]FEOBV). Each SDC and FDC loading map was compared with the ten PET maps using Pearson correlations across the same 99 cortical parcels. Two-sided *P*_spin_ values were obtained from the same 100,000 spherical rotations and FDR-corrected across the ten comparisons for each loading map (*P*_FDR_).

### Method 12. Validation in additional patients

To test whether the associations extended beyond the study cohort, we applied the SDC, FDC, and combined models fitted to all 160 patients to the 78 additional patients without refitting. Their SDC and FDC features were computed as in Methods 3 and 4, adjusted for lesion volume and standardized with the parameters estimated in the 160 patients, and combined into brain scores with the full-sample loadings.

Because many MMPI-2-RF items were unanswered, behavior scores were estimated from the answered items using ridge regression^53^. For each model and dimension, the regression was trained in the 160 patients to predict a weighted sum of the 23 T scores. Each weight was the full-sample behavior loading divided by the standard deviation of that scale after lesion volume adjustment in the 160 patients. The predictors were the 224 items answered by at least 95% of the additional patients (true, 1; false, 0), with unanswered items assigned the mean response of the 160 patients. The penalty was selected by leave-one-out cross-validation from 26 logarithmically spaced values between 1 and 10^5^. When the same missing-response patterns were imposed on the 160 patients, tenfold cross-validated estimates correlated with their actual scores at *r* = 0.75 to 0.81. The estimated scores of the additional patients were adjusted for lesion volume with the coefficients of the 160 patients.

Brain scores were compared with estimated behavior scores using Pearson correlations. One-sided *P*_permutation_ values were obtained from 10,000 permutations of the behavior scores across patients, and 95% confidence intervals from 10,000 bootstrap resamples. To compare regional associations, we correlated each volume-adjusted SDC and FDC feature with the combined behavior scores within each group, using full-sample scores in the 160 patients and estimated scores in the additional patients. We then correlated the two maps across the 116 regions, with one-sided *P*_permutation_ values from the same permutations. The FDC map of Somato-Cognitive Compromise in the additional patients was compared with the gene expression scores and the NET map as in Method 11, with two-sided *P*_spin_ values from the same spherical rotations.

## Data availability

Patient-level lesion masks and MMPI-2-RF scores are available under restricted access to protect patient privacy, subject to the policies and procedures of the Iowa Neurological Patient Registry. Data access may be requested by emailing Aaron D. Boes. Normative HCP-1065 tractography is available through DSI Studio (https://brain.labsolver.org/hcp_template.html), and GSP data are available through the project’s data access procedures (https://www.neuroinfo.org/gsp). AHBA microarray data are available from the Allen Institute (https://human.brain-map.org/static/download). The normative PET receptor and transporter maps are available through neuromaps (https://neuromaps.readthedocs.io/en/latest/user_guide/annotations.html).

## Code availability

Analyses used publicly available software: DSI Studio (22 January 2020 build) for structural mapping (https://github.com/frankyeh/DSI-Studio)^44^ with procedures from the Lesion Quantification Toolkit^20^, CCA-Zoo version 4.0.1 for rCCA (https://github.com/jameschapman19/cca_zoo)^60^, abagen version 0.1.3 for AHBA processing (https://github.com/rmarkello/abagen)^55^, neuromaps version 0.0.5 for PET map retrieval (https://github.com/netneurolab/neuromaps)^58^, BrainSpace version 0.1.22 for spherical rotations (https://github.com/MICA-MNI/BrainSpace)^61^, and scikit-learn version 1.8.0 for ridge regression (https://github.com/scikit-learn/scikit-learn). Enrichment analysis also used the Metascape web service (https://metascape.org)^57^.

## Author contributions

Y.J. conceptualized and designed the study, developed the code, performed data analyses, interpreted the results, and drafted and revised the manuscript. N.Z. calculated the MMPI-2-RF scores. J.B., C.B., and A.B. collected and curated the data. J.G. and A.D.B. contributed to conceptualization, advised on result interpretation, and revised the manuscript. D.T. advised on result interpretation and revised the manuscript. J.J. and M.Y.Z. conceptualized and designed the study, oversaw data analyses and interpretation, and revised the manuscript.

## Supplementary information

**Figure S1.**
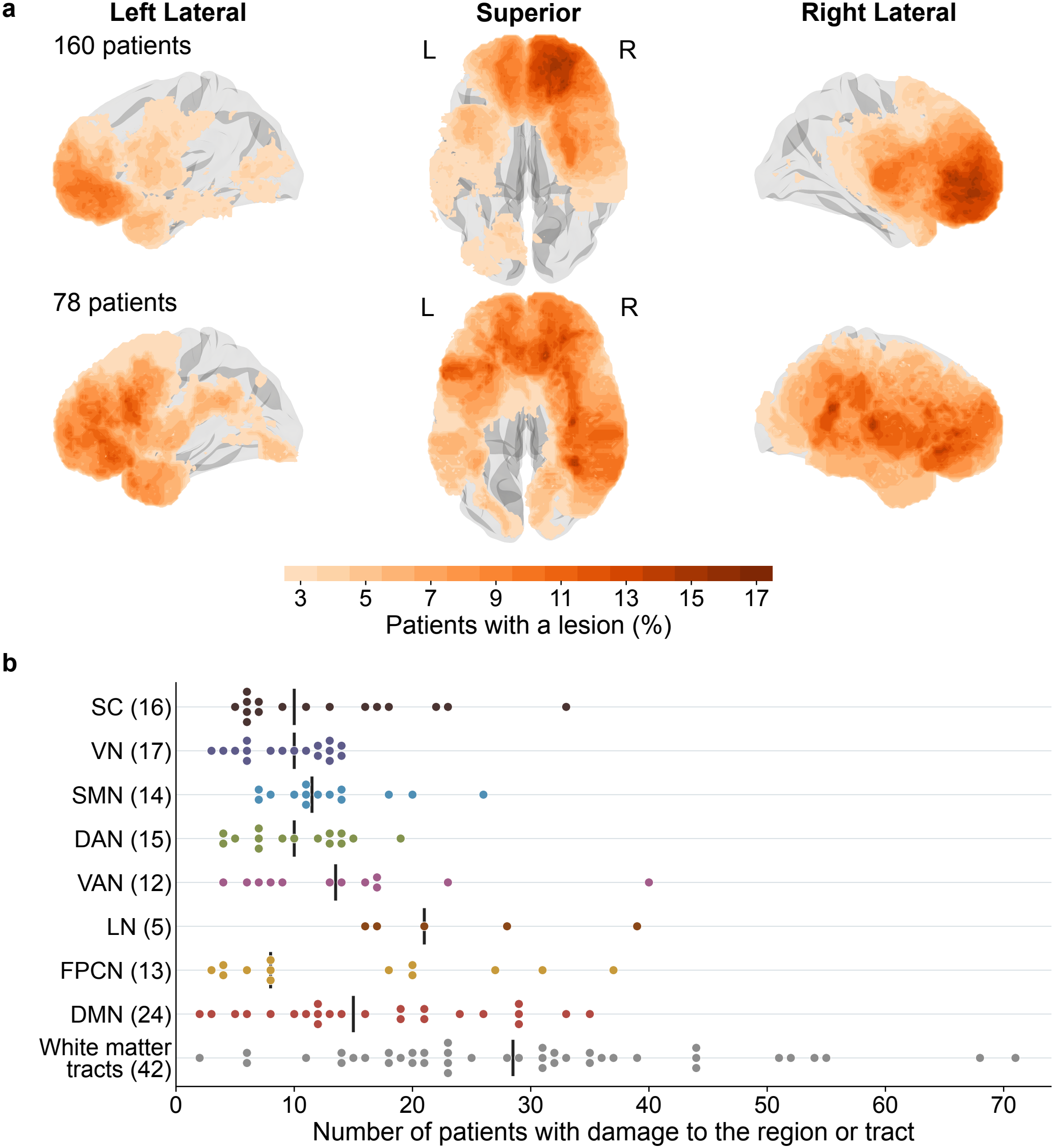
Lesion overlap and damage to brain regions and white matter tracts. **a**, Lesion overlap in the 160 patients of the study cohort and in the 78 additional patients with incomplete MMPI-2-RF responses. Colors show the highest percentage of patients with a lesion at any voxel along the line of sight, within one hemisphere for the lateral views. Voxels with lesions in fewer than 3% of patients are not shown. **b**, Number of the 160 patients with damage to each of the 116 brain regions and 42 white matter tracts used as location features. Each dot represents one region or tract, and black vertical lines indicate the median of each group. Numbers in parentheses are the numbers of regions or tracts.

**Figure S2.**
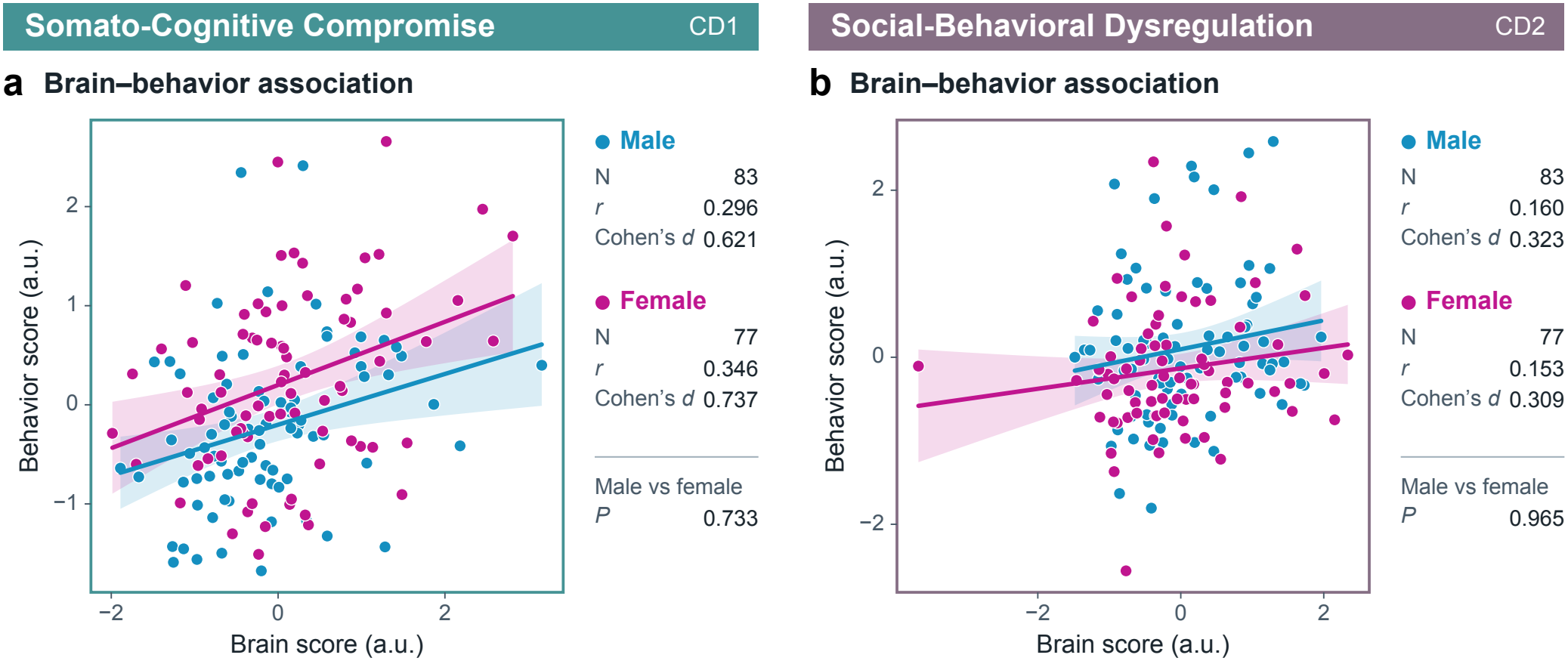
Correlations between combined brain and behavior scores in female and male patients. Analyses were performed on 160 patients. **a**, Somato-Cognitive Compromise. **b**, Social-Behavioral Dysregulation. Within each gender group, Pearson correlations were calculated between the combined brain and behavior scores, averaged for each patient across the test sets that included the patient, and compared between groups using a two-sided Fisher *r*-to-*z* test. Lines show linear fits with 95% confidence intervals.

**Figure S3.**
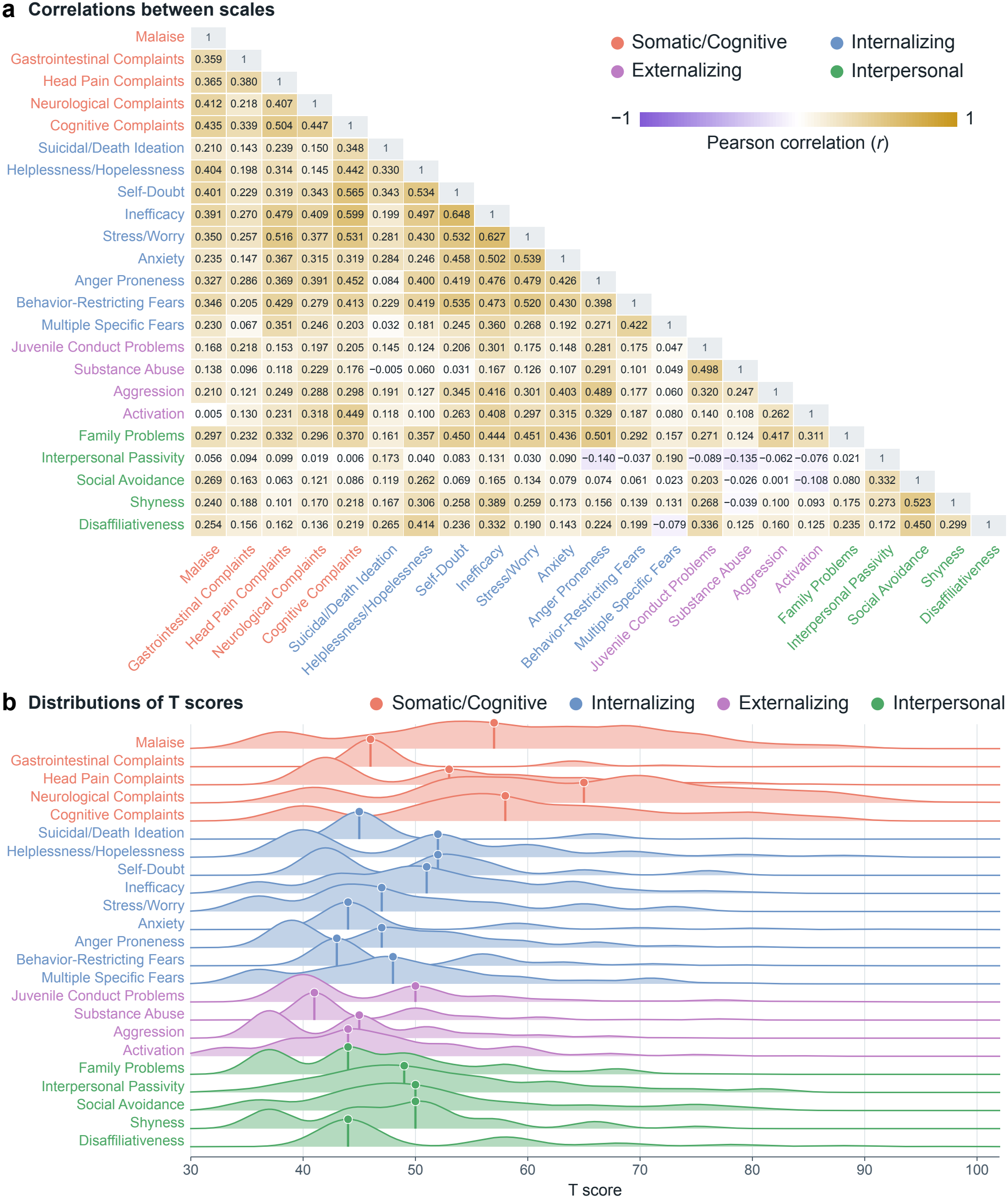
Correlation and distribution of scores across MMPI-2-RF Specific Problems scales. Analyses were performed on 160 patients. **a**, Pearson correlations between the 23 MMPI-2-RF Specific Problems scales^37^. **b**, Kernel density estimates of T scores for each scale. Vertical lines with dots indicate the median. Scales are grouped by MMPI-2-RF domains. Higher scores represent greater severity.

**Figure S4.**
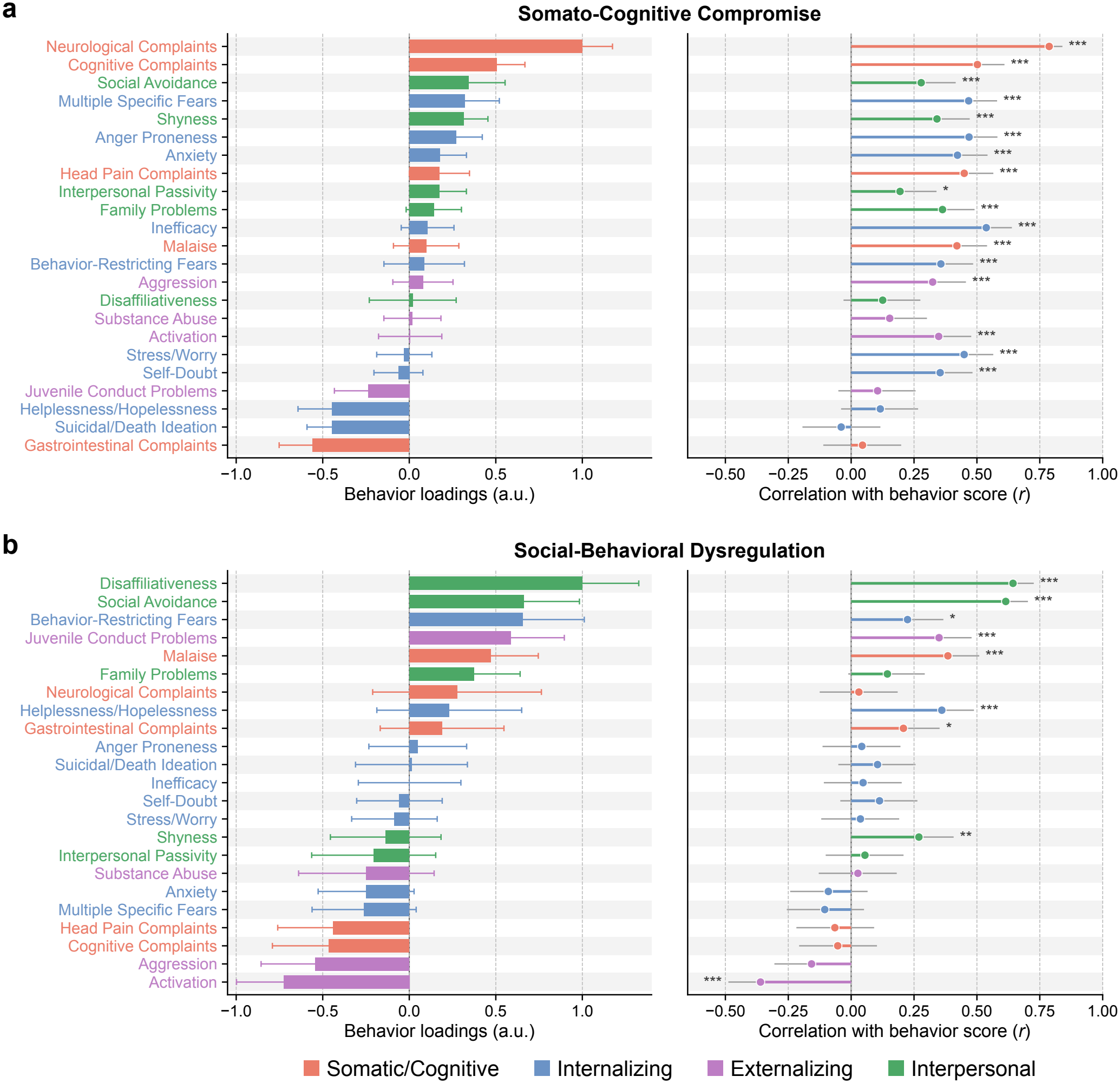
Behavior loadings and correlations between MMPI-2-RF scales and behavior scores in the combined model. Analyses were performed on 160 patients. **a**, Somato-Cognitive Compromise. **b**, Social-Behavioral Dysregulation. Left, behavior loadings shown in Fig. 4 a,e (means with SD error bars across the 1,000 training sets), by which the scales in both columns are ordered. Right, Pearson correlations between the T scores of each scale and the combined behavior scores of the same dimension, averaged for each patient across the test sets that included the patient, with 95% confidence intervals. Asterisks indicate FDR-corrected significance across the 23 scales within each dimension, with one, two, and three asterisks denoting *P*_FDR_ *<* 0.05, *<* 0.01, and *<* 0.001, respectively. Each behavior score is a weighted sum of the 23 scales, with the loadings as weights, so the correlation of a scale with the score depends on both its own loading and its correlations with the other weighted scales.

**Figure S5.**
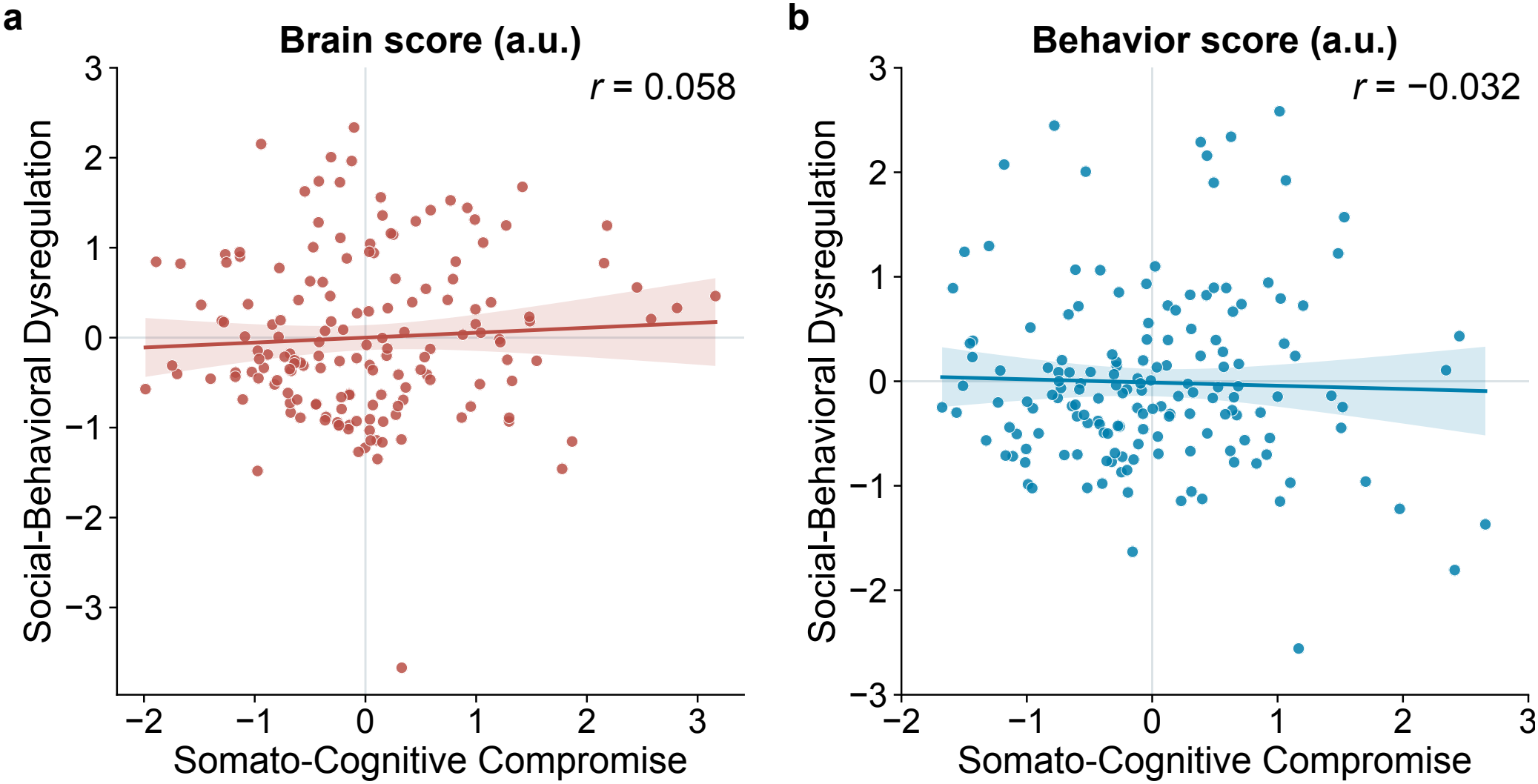
Relationships between the Somato-Cognitive Compromise and Social-Behavioral Dysregulation dimensions in the combined model. Analyses were performed on 160 patients. **a**, Combined brain scores. **b**, Combined behavior scores. Each point represents one patient’s scores averaged across the test sets that included the patient. Lines show linear fits with 95% confidence intervals, and *r* denotes the Pearson correlation between the two dimensions. Scores are shown in a.u.

**Figure S6.**
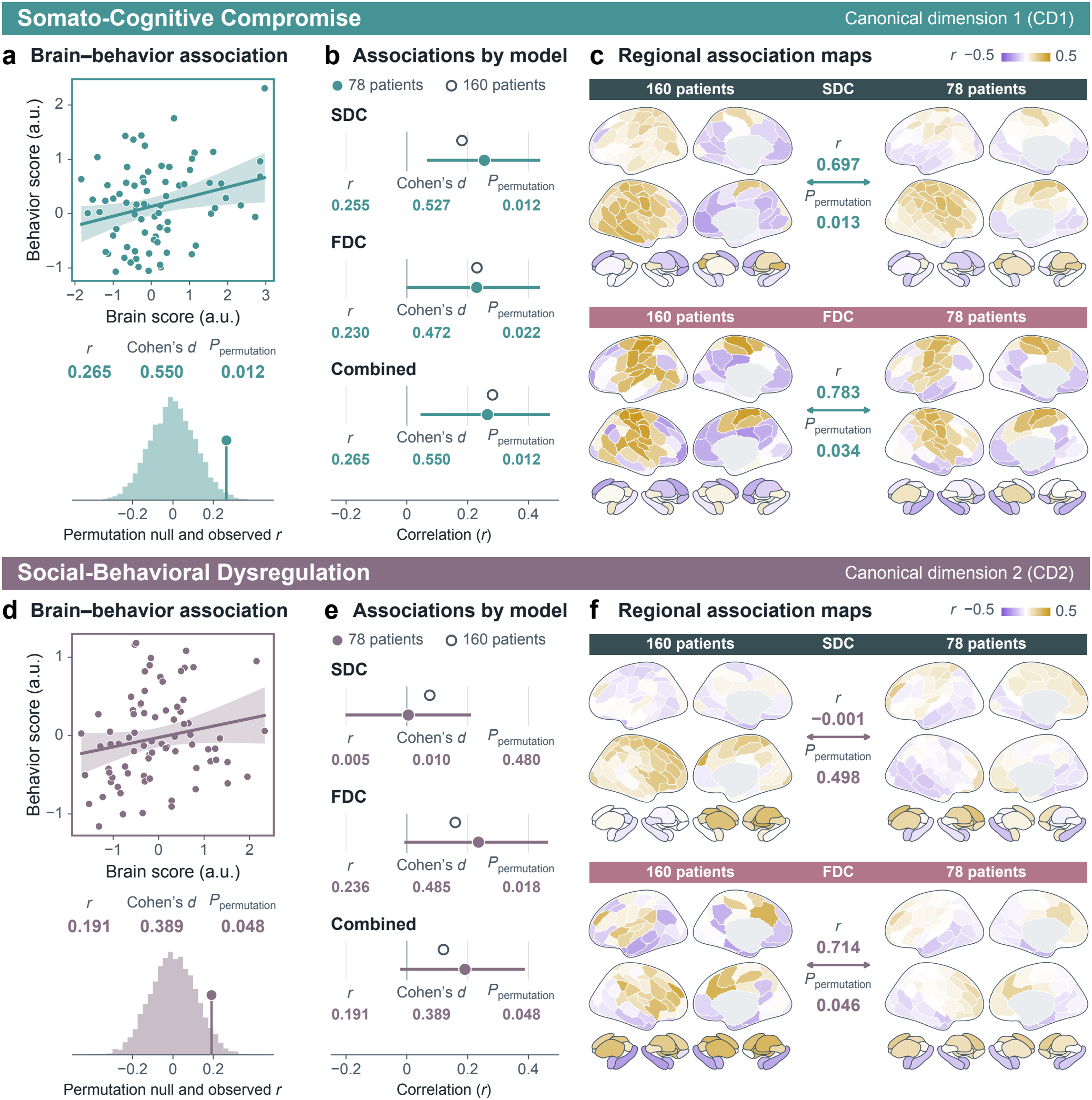
Brain–behavior associations in additional patients. Models fitted to the 160 patients of the study cohort were applied to 78 additional patients. **a,d**, Correlations between combined brain scores and estimated behavior scores for Somato-Cognitive Compromise and Social-Behavioral Dysregulation, respectively, across the 78 patients. Each point represents one patient. Lines show linear fits with 95% confidence intervals. Histograms show null distributions from 10,000 permutations of the behavior scores. Cohen’s *d* was derived from the observed correlation. *P*_permutation_ values are one-sided. **b,e**, Correlations between brain and behavior scores for the SDC, FDC, and combined models, with 95% bootstrap confidence intervals. Values for the 160 patients are the means of the 1,000 test set correlations. **c,f**, Regional association maps. Colors show Pearson correlations of each SDC and FDC feature with the combined behavior scores within each group. The printed *r* is the correlation between the two maps across the 116 regions, with one-sided *P*_permutation_ values from 10,000 permutations.

**Figure S7.**
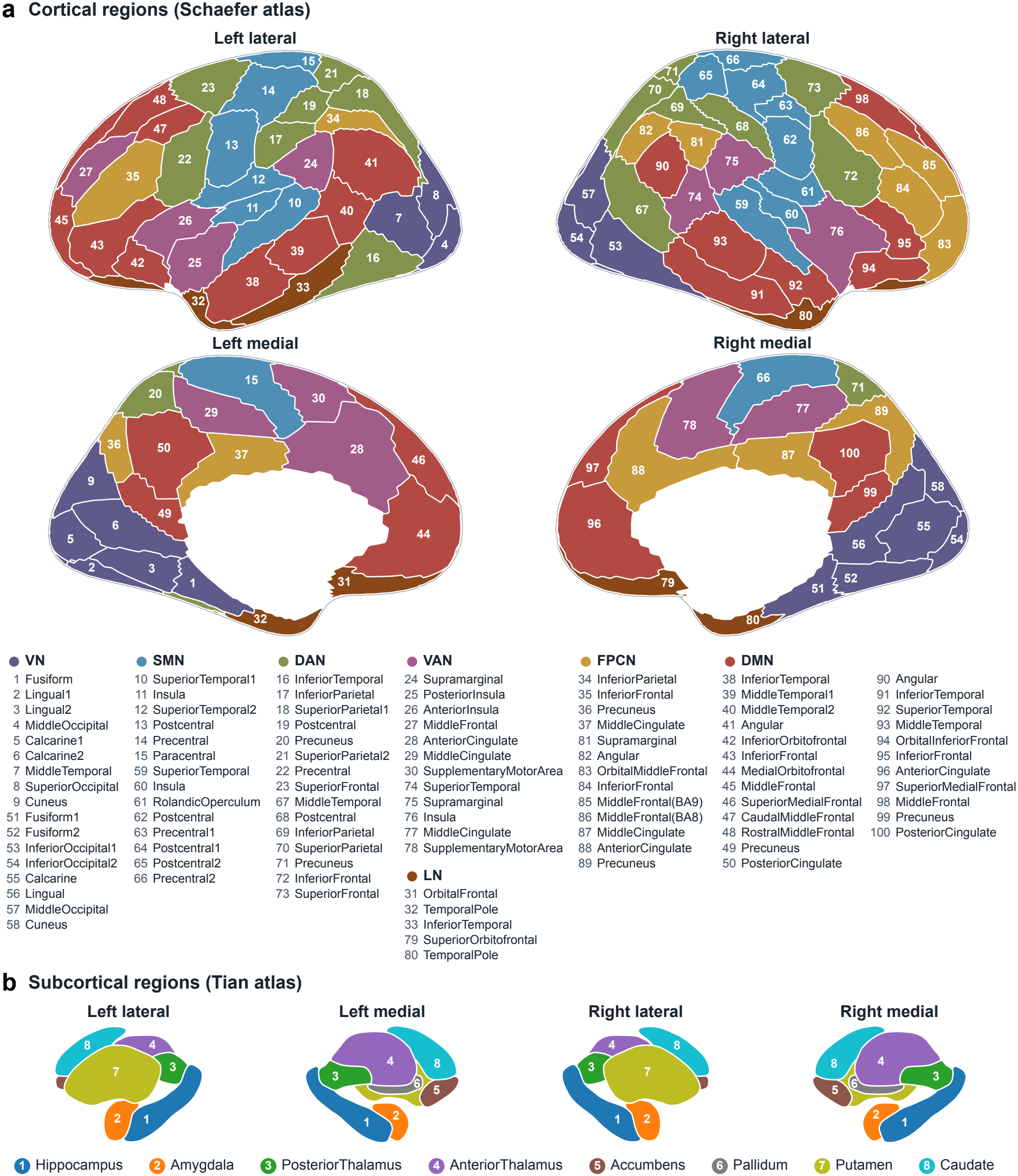
Cortical and subcortical atlas regions used for network feature extraction. **a**, Schaefer-100 cortical parcellation, with regions grouped by network. **b**, Tian subcortical parcellation. The combined parcellation comprised 100 cortical and 16 subcortical regions, yielding 116 regions used to summarize structural and functional network features.

**Figure S8.**
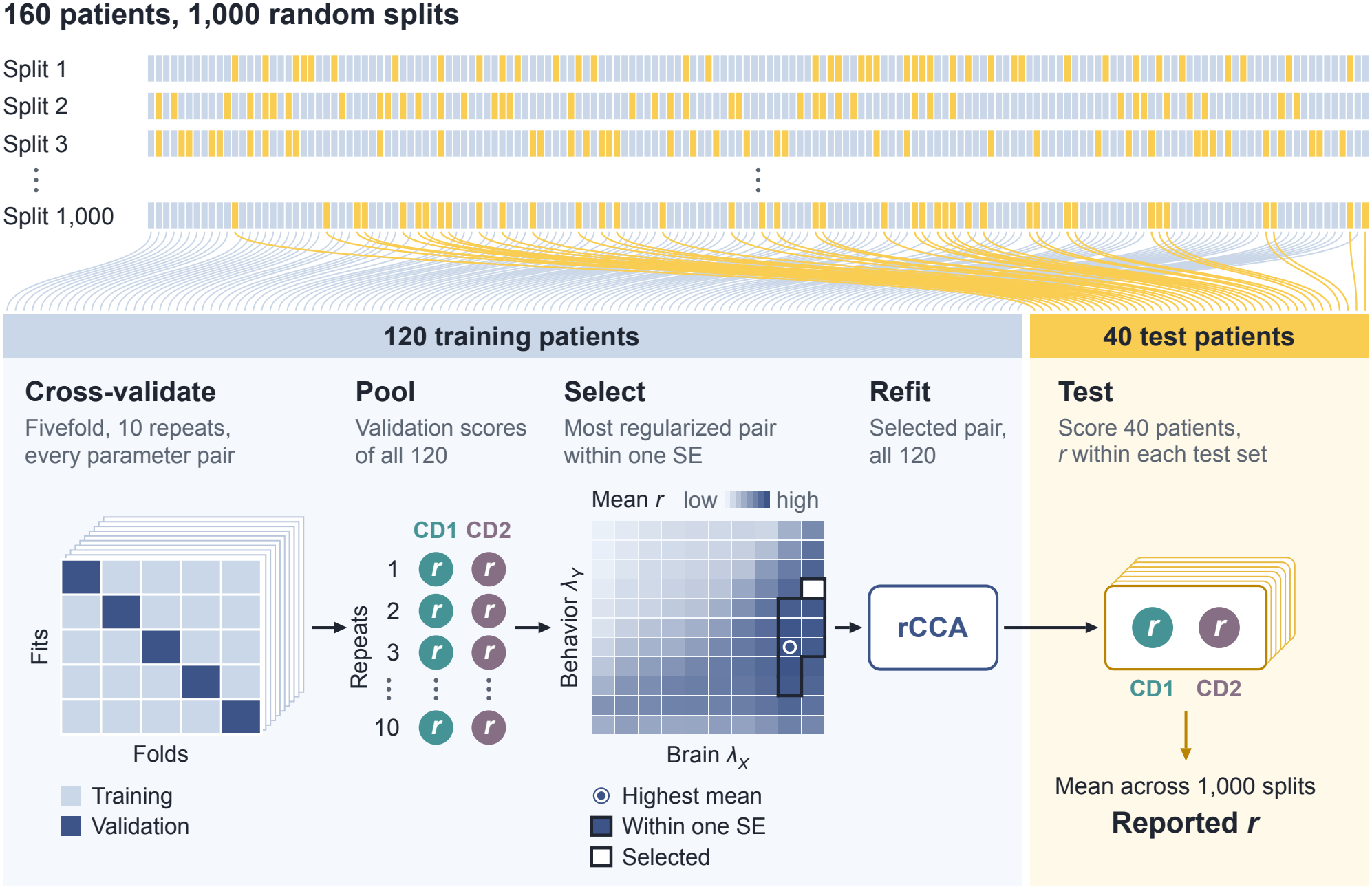
Repeated random splits with nested, repeated fivefold tuning for rCCA. Each of 1,000 random splits set aside 40 of 160 patients for testing. Within each training set, we evaluated every regularization parameter pair using the same ten stratified fivefold partitions of 120 patients. For each partition, we pooled validation scores across the five folds and calculated the Pearson correlation between brain and behavior scores separately for CD1 and CD2. Among parameter pairs whose mean correlation across the ten partitions and both dimensions was within one standard error (SE) of the highest mean, we selected the pair with the strongest brain regularization (*λ_X_* ) and then the strongest behavioral regularization (*λ_Y_* ), and refitted the model on all 120 training patients. For each dimension, we calculated the correlation within each test set and averaged it across the 1,000 splits to obtain the reported correlation (Methods 6 and 7). The parameter grid shows the combined model in split 1,000; darker cells indicate higher mean correlations.

**Figure S9.**
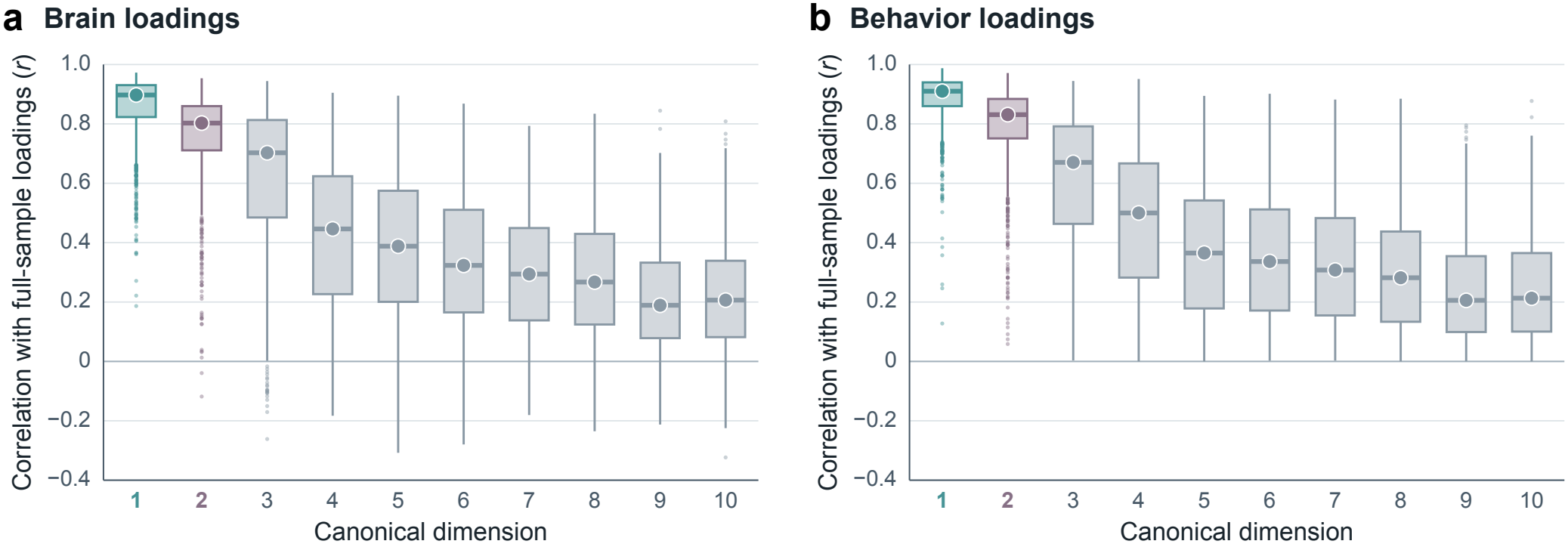
Agreement of canonical dimensions across training sets. Distributions of Pearson correlation coefficients between the full-sample loadings and the rCCA loadings of the 1,000 training sets. Components in each training set and in the full-sample fit were kept in their fitted order. The signs of all ten dimensions in each training set were aligned to the full-sample fit using behavior loadings. **a**, Correlation coefficients of combined brain loadings across training sets. **b**, Correlation coefficients of behavior loadings across training sets. These values cannot be negative because the signs were aligned using behavior loadings. Center lines and large dots show medians, boxes the interquartile range, whiskers the most extreme values within 1.5 times the interquartile range of the box, and small dots the values beyond the whiskers.

**Table S1.** Characteristics of the study cohort and the additional patients. Values are means with standard deviations (SD), medians with interquartile ranges (IQR), or counts with percentages.

| Characteristic | Study cohort (N = 160) | Additional patients (N = 78) |
|---|---|---|
| Age at lesion imaging, mean (SD), y | 51.2 (14.0) | 52.9 (14.0) |
| Education, mean (SD), y | 14.3 (2.5) | 13.3 (2.9) |
| Time from lesion onset to imaging, median (IQR), y | 1.09 (0.58 to 3.45) | 2.18 (0.87 to 6.60) |
| Time from lesion onset to MMPI-2-RF testing, median (IQR), y | 2.66 (1.41 to 8.36) | 2.72 (1.41 to 5.61) |
| Lesion volume, median (IQR), cm<sup>3</sup> | 17.56 (6.85 to 51.24) | 33.70 (9.60 to 61.35) |
| Gender, No. (%) |  |  |
| Female | 77 (48.1) | 34 (43.6) |
| Male | 83 (51.9) | 44 (56.4) |
| Handedness, No. (%) |  |  |
| Left | 18 (11.3) | 3 (3.8) |
| Right | 142 (88.8) | 75 (96.2) |
| Race, No. (%) |  |  |
| American Indian | 2 (1.3) | 0 |
| African American | 0 | 3 (3.8) |
| Other | 1 (0.6) | 0 |
| Unknown | 3 (1.9) | 2 (2.6) |
| White | 154 (96.3) | 73 (93.6) |
| Ethnicity, No. (%) |  |  |
| Not Hispanic | 155 (96.9) | 76 (97.4) |
| Unknown | 5 (3.1) | 2 (2.6) |
| Lesion etiology, No. (%)<sup>a</sup> |  |  |
| Ischemic stroke | 69 (43.1) | 43 (55.1) |
| Hemorrhagic stroke | 37 (23.1) | 18 (23.1) |
| Surgical resection | 44 (27.5) | 11 (14.1) |
| Trauma | 6 (3.8) | 3 (3.8) |
| Other | 4 (2.5) | 3 (3.8) |
| Imaging modality, No. (%) |  |  |
| Magnetic resonance imaging | 137 (85.6) | 64 (82.1) |
| Computed tomography | 23 (14.4) | 14 (17.9) |
| Lesion laterality, No. (%) |  |  |
| Bilateral | 57 (35.6) | 28 (35.9) |
| Left | 57 (35.6) | 29 (37.2) |
| Right | 46 (28.8) | 21 (26.9) |

<sup>a</sup>Hemorrhagic stroke includes clipped subarachnoid hemorrhage. Surgical resection includes tumor, arteriovenous malformation or cavernoma, abscess, cyst, and epilepsy procedures. Trauma includes closed and penetrating injuries. Other etiologies include encephalitis and unresected cyst. Lesion volume was derived from the binary 2-mm Montreal Neurological Institute 152 (MNI152) lesion masks. Percentages may not sum to 100 because of rounding.

**Table S2.** Top 20 brain features of the SDC model. Regions are the top 20 SDC features displayed in Fig. 2 c,g for CD1 and CD2, ranked by their absolute mean loadings across the 1,000 training sets. Loadings were normalized to unit L2 norm within each training set before averaging. Within each dimension, training set means and SDs were scaled by the largest absolute mean, and full-sample loadings, the values displayed in the maps, by the largest absolute full-sample loading. Numerals distinguish parcels that share an anatomical name within a network and hemisphere. BA, Brodmann area.

| Rank | Region | Hemisphere | Network | Training set loading, mean (SD) | Full-sample loading |
|---|---|---|---|---|---|
| **CD1** |  |  |  |  |  |
| 1 | InferiorTemporal | Right | DMN | 1.00 (0.30) | 1.00 |
| 2 | Postcentral2 | Right | SMN | 0.94 (0.30) | 0.90 |
| 3 | Postcentral1 | Right | SMN | 0.93 (0.32) | 0.91 |
| 4 | Postcentral | Right | SMN | 0.89 (0.33) | 0.96 |
| 5 | PosteriorThalamus | Right | SC | 0.88 (0.29) | 0.89 |
| 6 | MiddleTemporal | Right | DMN | 0.84 (0.32) | 0.91 |
| 7 | SuperiorTemporal | Right | VAN | 0.80 (0.37) | 0.92 |
| 8 | Pallidum | Right | SC | 0.80 (0.44) | 0.71 |
| 9 | SuperiorFrontal | Right | DAN | 0.80 (0.40) | 0.73 |
| 10 | Precentral2 | Right | SMN | 0.79 (0.33) | 0.78 |
| 11 | InferiorOccipital1 | Right | VN | 0.76 (0.33) | 0.74 |
| 12 | Precentral1 | Right | SMN | 0.76 (0.36) | 0.77 |
| 13 | MiddleTemporal | Right | DAN | 0.75 (0.30) | 0.74 |
| 14 | Precuneus | Right | FPCN | −0.71 (0.39) | −0.75 |
| 15 | Angular | Right | DMN | 0.70 (0.32) | 0.74 |
| 16 | SuperiorParietal2 | Left | DAN | 0.68 (0.42) | 0.75 |
| 17 | Precuneus | Right | DMN | −0.68 (0.36) | −0.73 |
| 18 | SuperiorTemporal | Right | DMN | 0.65 (0.41) | 0.56 |
| 19 | Supramarginal | Right | FPCN | 0.63 (0.32) | 0.56 |
| 20 | Lingual | Right | VN | −0.62 (0.36) | −0.69 |
| **CD2** |  |  |  |  |  |
| 1 | SuperiorMedialFrontal | Right | DMN | 1.00 (0.36) | 1.00 |
| 2 | MiddleFrontal | Right | DMN | 0.64 (0.32) | 0.71 |
| 3 | MiddleFrontal(BA9) | Right | FPCN | 0.61 (0.31) | 0.63 |
| 4 | Pallidum | Right | SC | 0.52 (0.33) | 0.62 |
| 5 | MiddleFrontal | Left | VAN | 0.48 (0.28) | 0.48 |
| 6 | MiddleCingulate | Right | VAN | 0.47 (0.27) | 0.44 |
| 7 | Fusiform2 | Right | VN | 0.42 (0.43) | 0.48 |
| 8 | Caudate | Right | SC | 0.42 (0.28) | 0.42 |
| 9 | Putamen | Right | SC | 0.40 (0.25) | 0.45 |
| 10 | SuperiorFrontal | Right | DAN | 0.40 (0.31) | 0.46 |
| 11 | MiddleTemporal | Left | VN | −0.40 (0.25) | −0.32 |
| 12 | SuperiorTemporal | Right | VAN | −0.39 (0.24) | −0.30 |
| 13 | TemporalPole | Left | LN | −0.38 (0.28) | −0.38 |
| 14 | Accumbens | Right | SC | 0.38 (0.24) | 0.37 |
| 15 | InferiorFrontal | Right | DMN | 0.37 (0.24) | 0.45 |
| 16 | InferiorFrontal | Right | FPCN | 0.37 (0.22) | 0.42 |
| 17 | SuperiorFrontal | Left | DAN | −0.36 (0.24) | −0.34 |
| 18 | Precentral | Left | SMN | −0.36 (0.21) | −0.31 |
| 19 | OrbitalMiddleFrontal | Right | FPCN | 0.34 (0.21) | 0.32 |
| 20 | Postcentral | Right | DAN | −0.33 (0.23) | −0.24 |

**Table S3.** Top 20 brain features of the FDC model. Regions are the top 20 FDC features displayed in Fig. 3 c,g for CD1 and CD2, ranked by their absolute mean loadings across the 1,000 training sets. Loadings were normalized to unit L2 norm within each training set before averaging. Within each dimension, training set means and SDs were scaled by the largest absolute mean, and full-sample loadings, the values displayed in the maps, by the largest absolute full-sample loading. Numerals distinguish parcels that share an anatomical name within a network and hemisphere.

| Rank | Region | Hemisphere | Network | Training set loading, mean (SD) | Full-sample loading |
|---|---|---|---|---|---|
| **CD1** |  |  |  |  |  |
| 1 | MiddleTemporal | Right | DAN | 1.00 (0.34) | 1.00 |
| 2 | Postcentral1 | Right | SMN | 0.95 (0.26) | 0.96 |
| 3 | Postcentral2 | Right | SMN | 0.93 (0.19) | 0.90 |
| 4 | SuperiorTemporal | Right | VAN | 0.90 (0.29) | 0.87 |
| 5 | SuperiorParietal2 | Left | DAN | 0.90 (0.15) | 0.86 |
| 6 | Precentral | Left | SMN | 0.90 (0.29) | 0.93 |
| 7 | Postcentral | Right | DAN | 0.85 (0.15) | 0.79 |
| 8 | Precentral2 | Right | SMN | 0.82 (0.30) | 0.85 |
| 9 | Paracentral | Left | SMN | 0.82 (0.31) | 0.86 |
| 10 | MiddleTemporal2 | Left | DMN | 0.77 (0.37) | 0.86 |
| 11 | Postcentral | Right | SMN | 0.71 (0.27) | 0.72 |
| 12 | Precentral1 | Right | SMN | 0.71 (0.18) | 0.66 |
| 13 | SuperiorTemporal | Right | SMN | 0.71 (0.26) | 0.66 |
| 14 | Calcarine1 | Left | VN | −0.71 (0.23) | −0.72 |
| 15 | MiddleTemporal | Left | VN | 0.69 (0.18) | 0.67 |
| 16 | Postcentral | Left | DAN | 0.68 (0.18) | 0.64 |
| 17 | Precuneus | Left | FPCN | −0.67 (0.22) | −0.68 |
| 18 | Insula | Right | SMN | 0.66 (0.25) | 0.62 |
| 19 | MiddleTemporal | Right | DMN | 0.65 (0.31) | 0.68 |
| 20 | RolandicOperculum | Right | SMN | 0.64 (0.21) | 0.56 |
| **CD2** |  |  |  |  |  |
| 1 | MiddleFrontal(BA9) | Right | FPCN | 1.00 (0.20) | 1.00 |
| 2 | AnteriorCingulate | Right | FPCN | 0.86 (0.22) | 0.85 |
| 3 | Caudate | Right | SC | 0.77 (0.26) | 0.76 |
| 4 | MiddleFrontal | Left | VAN | 0.75 (0.21) | 0.73 |
| 5 | Pallidum | Right | SC | 0.73 (0.25) | 0.77 |
| 6 | AnteriorThalamus | Right | SC | 0.72 (0.29) | 0.72 |
| 7 | AnteriorCingulate | Left | VAN | 0.70 (0.23) | 0.71 |
| 8 | Putamen | Right | SC | 0.64 (0.25) | 0.68 |
| 9 | Caudate | Left | SC | 0.61 (0.24) | 0.57 |
| 10 | Supramarginal | Right | FPCN | 0.61 (0.19) | 0.60 |
| 11 | Pallidum | Left | SC | 0.59 (0.26) | 0.58 |
| 12 | Putamen | Left | SC | 0.57 (0.24) | 0.58 |
| 13 | TemporalPole | Left | LN | −0.57 (0.26) | −0.57 |
| 14 | CaudalMiddleFrontal | Left | DMN | −0.55 (0.26) | −0.63 |
| 15 | Fusiform | Left | VN | −0.54 (0.21) | −0.57 |
| 16 | AnteriorThalamus | Left | SC | 0.50 (0.32) | 0.47 |
| 17 | Hippocampus | Left | SC | −0.49 (0.17) | −0.51 |
| 18 | Insula | Right | VAN | 0.47 (0.19) | 0.52 |
| 19 | Fusiform1 | Right | VN | −0.46 (0.21) | −0.47 |
| 20 | Amygdala | Left | SC | −0.45 (0.24) | −0.44 |

**Table S4.** Top 20 brain features of the combined model. Regions are the top 20 of the 232 SDC and FDC features, displayed in Fig. 4 c,g for Somato-Cognitive Compromise and Social-Behavioral Dysregulation and ranked by their absolute mean loadings across the 1,000 training sets. Loadings were normalized to unit L2 norm within each training set before averaging. Within each dimension, training set means and SDs were scaled by the largest absolute mean, and full-sample loadings, the values displayed in the maps, by the largest absolute full-sample loading, each across all 232 features. Numerals distinguish parcels that share an anatomical name within a network and hemisphere.

| Rank | Modality | Region | Hemisphere | Network | Training set loading, mean (SD) | Full-sample loading |
|---|---|---|---|---|---|---|
| **Somato-Cognitive Compromise** |  |  |  |  |  |  |
| 1 | SDC | InferiorTemporal | Right | DMN | 1.00 (0.25) | 0.99 |
| 2 | FDC | Precentral | Left | SMN | 0.97 (0.29) | 1.00 |
| 3 | FDC | Postcentral1 | Right | SMN | 0.94 (0.28) | 0.95 |
| 4 | SDC | PosteriorThalamus | Right | SC | 0.90 (0.23) | 0.87 |
| 5 | FDC | SuperiorParietal2 | Left | DAN | 0.89 (0.18) | 0.87 |
| 6 | FDC | Postcentral2 | Right | SMN | 0.88 (0.23) | 0.87 |
| 7 | SDC | Postcentral2 | Right | SMN | 0.88 (0.25) | 0.81 |
| 8 | FDC | MiddleTemporal | Right | DAN | 0.87 (0.28) | 0.89 |
| 9 | FDC | Paracentral | Left | SMN | 0.86 (0.29) | 0.88 |
| 10 | FDC | Precentral2 | Right | SMN | 0.84 (0.28) | 0.85 |
| 11 | FDC | MiddleTemporal2 | Left | DMN | 0.83 (0.27) | 0.88 |
| 12 | SDC | InferiorOccipital1 | Right | VN | 0.83 (0.28) | 0.84 |
| 13 | SDC | SuperiorTemporal | Right | VAN | 0.81 (0.31) | 0.84 |
| 14 | SDC | MiddleTemporal | Right | DAN | 0.81 (0.28) | 0.82 |
| 15 | SDC | Postcentral | Right | SMN | 0.80 (0.24) | 0.76 |
| 16 | SDC | Precuneus | Left | DMN | −0.80 (0.27) | −0.80 |
| 17 | SDC | Angular | Right | DMN | 0.79 (0.28) | 0.80 |
| 18 | FDC | Postcentral | Right | DAN | 0.76 (0.20) | 0.71 |
| 19 | SDC | Postcentral1 | Right | SMN | 0.76 (0.29) | 0.68 |
| 20 | SDC | MiddleTemporal | Right | DMN | 0.75 (0.26) | 0.76 |
| **Social-Behavioral Dysregulation** |  |  |  |  |  |  |
| 1 | SDC | SuperiorMedialFrontal | Right | DMN | 1.00 (0.29) | 1.00 |
| 2 | FDC | MiddleFrontal(BA9) | Right | FPCN | 0.82 (0.20) | 0.78 |
| 3 | FDC | AnteriorCingulate | Right | FPCN | 0.66 (0.24) | 0.60 |
| 4 | SDC | Pallidum | Right | SC | 0.63 (0.26) | 0.66 |
| 5 | FDC | MiddleFrontal | Left | VAN | 0.62 (0.18) | 0.58 |
| 6 | SDC | MiddleFrontal | Right | DMN | 0.60 (0.28) | 0.60 |
| 7 | SDC | MiddleFrontal | Left | VAN | 0.56 (0.23) | 0.56 |
| 8 | SDC | MiddleFrontal(BA9) | Right | FPCN | 0.55 (0.24) | 0.51 |
| 9 | FDC | AnteriorCingulate | Left | VAN | 0.52 (0.21) | 0.49 |
| 10 | FDC | Supramarginal | Right | FPCN | 0.51 (0.16) | 0.48 |
| 11 | FDC | Caudate | Right | SC | 0.49 (0.28) | 0.44 |
| 12 | FDC | Pallidum | Right | SC | 0.47 (0.23) | 0.44 |
| 13 | FDC | AnteriorThalamus | Right | SC | 0.47 (0.28) | 0.41 |
| 14 | SDC | Putamen | Right | SC | 0.46 (0.21) | 0.44 |
| 15 | SDC | Fusiform2 | Right | VN | 0.45 (0.46) | 0.50 |
| 16 | SDC | AnteriorThalamus | Right | SC | 0.44 (0.29) | 0.48 |
| 17 | FDC | Fusiform | Left | VN | −0.44 (0.18) | −0.44 |
| 18 | SDC | SuperiorFrontal | Right | DAN | 0.43 (0.25) | 0.45 |
| 19 | SDC | MiddleCingulate | Right | VAN | 0.43 (0.27) | 0.40 |
| 20 | FDC | TemporalPole | Left | LN | −0.43 (0.21) | −0.43 |

**Table S5.**
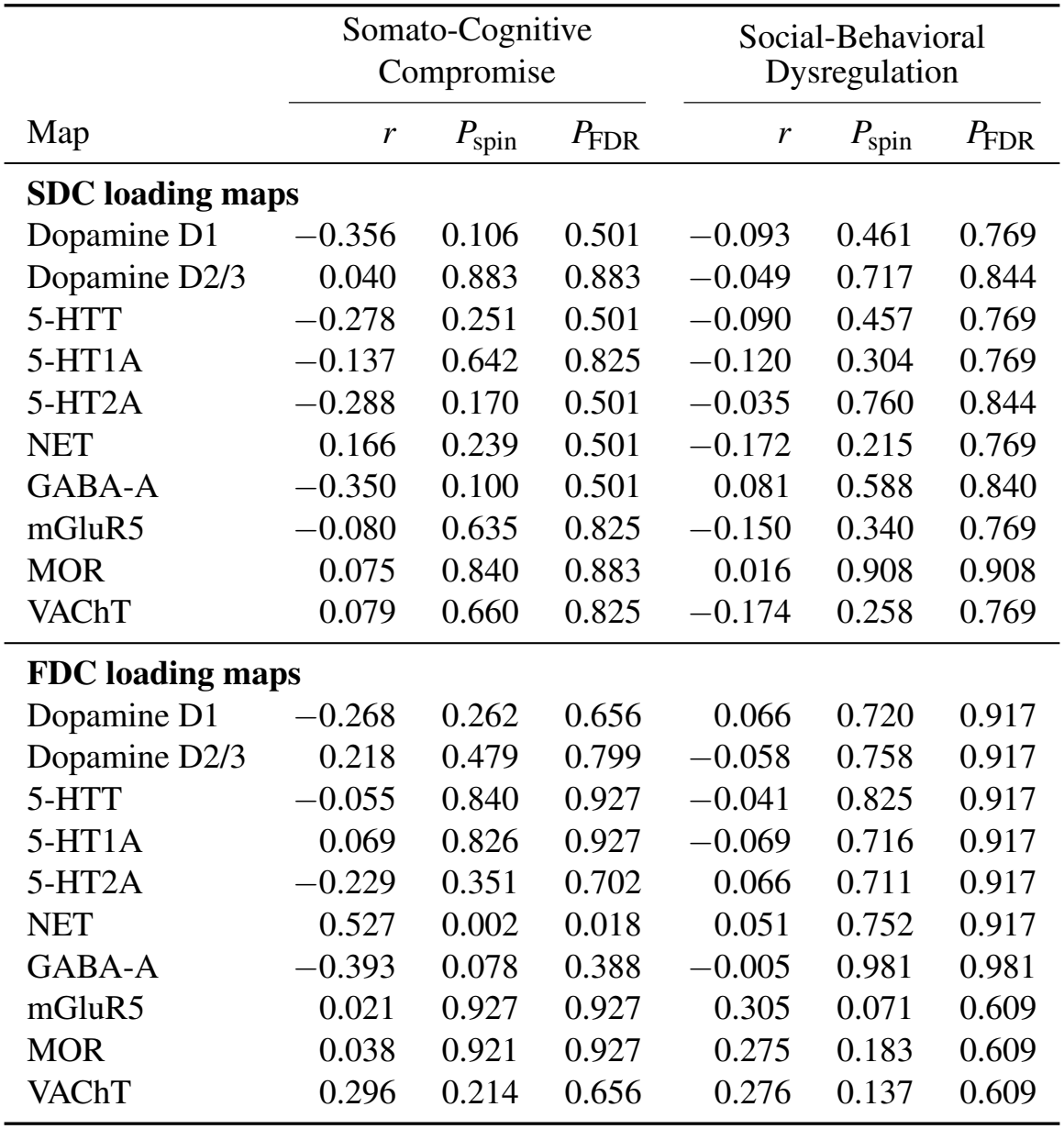
Spatial correspondence between SDC and FDC loading maps and normative PET receptor and transporter maps. Pearson correlations between each combined-model SDC and FDC loading map and each PET map across 99 cortical parcels. Two-sided *P*_spin_ values were obtained from 100,000 spherical rotations and FDR-corrected across the ten maps for each loading map (*P*_FDR_).

**Table S6.**
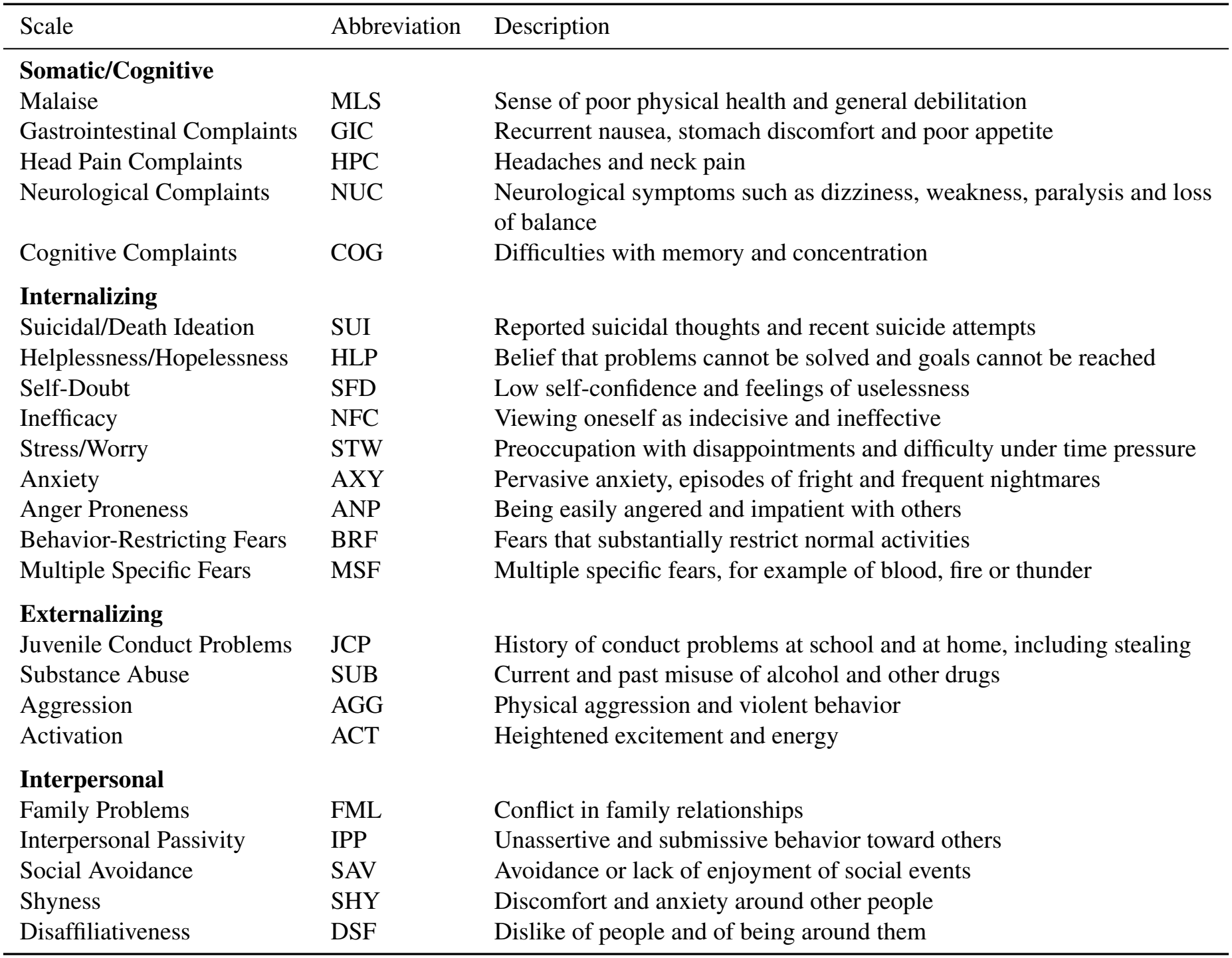
MMPI-2-RF Specific Problems scales. Scales are grouped by the four MMPI-2-RF domains. Descriptions summarize the scale content given in the MMPI-2-RF Technical Manual^62^; higher scores indicate more of the described content.

